# CARD: causal representation and continuous dynamics for generalizable cellular perturbation response prediction

**DOI:** 10.64898/2026.11.26.769387

**Authors:** Leiliang Fan, Yuezhu Wang, Chaoyi Yin, Sili Shan, Qingyun Gu, Yinuo Liu, Hao Li, Haonan Lu, Meiyu Chen, Bozheng Lu, Xin Gao, Xiaoyue Feng, Huiyan Sun

## Abstract

Predicting cellular responses to genetic perturbations remains challenging because systematic variation can obscure perturbation-specific effects, while endpoint-based models provide limited insight into how interventions reshape cellular states. Here we introduce CARD, a generative framework coupling causal regulatory representation with continuous dynamics to model perturbation-induced responses. CARD integrates initial cellular state, perturbed-gene semantics and local causal regulatory context to condition a rectified-flow model of continuous transitions from unperturbed to perturbed states. Across five single-cell perturbation datasets, CARD consistently outperformed established methods for single-gene, dual-gene and unseen perturbations. Beyond predictive accuracy, CARD preferentially recovered perturbation-specific responses robust to systematic bias across cell-cycle phases and identified key regulators of disease-associated cellular transitions. CARD can also generalized from genetic perturbations to drug-induced transcriptional responses through drug-associated gene proxies. Together, these results establish CARD as a causally grounded and dynamic framework for generalizable intervention modelling, advancing virtual-cell models towards more reliable prediction of cellular responses.

## Introduction

Genetic perturbations provide a powerful means to uncover causal relationships between molecular regulators and cellular phenotypes, offering a foundation for understanding cell-state transitions, disease progression, and therapeutic vulnerabilities^1,2^. Advances in single-cell CRISPR screening, including Perturb-seq, now enable transcriptome-wide characterization of cellular responses to targeted genetic interventions at unprecedented resolution^3,4^. Yet, the experimentally accessible perturbation space remains vanishingly small relative to the dual-gene complexity of the genome. Computational models must therefore infer responses to perturbations that are sparsely sampled or entirely absent from experimental data. This challenge is compounded by the substantial non-perturbation-associated variation inherent to single-cell measurements: batch effects, technical noise, cell-state heterogeneity, and latent confounders can generate transcriptional differences that are correlated with, but not caused by, the perturbation itself. Distinguishing genuine perturbation-induced responses from such systematic variation is therefore essential for models that aim not merely to reproduce observed expression patterns, but to predict the consequences of interventions.

Recent advances in representation learning, generative modelling and biological knowledge integration have substantially improved the prediction of cellular responses to perturbations. Methods such as CPA^5^ and BioLord^6^ learn structured latent representations of perturbation-associated transcriptomic changes, whereas GEARS^7^ incorporates prior gene relationships through graph neural networks to generalize across dual-gene perturbations. Yet perturbation prediction poses a fundamentally different problem from observational state modelling. A genetic perturbation is an intervention, and the central question is therefore not simply which transcriptional state is associated with a perturbation, but which cellular changes are attributable to it. Observed differences between unperturbed and perturbed cells do not necessarily provide this distinction, as cellular heterogeneity, technical effects and other systematic variation can contribute substantially to apparent perturbation responses^8-10^. Models that primarily learn statistical mappings between observed states may absorb such variation and propagate it into their predictions, generating false-positive responses even when overall reconstruction accuracy is high. For predictive virtual cells, reconstruction accuracy alone is therefore insufficient to establish intervention specificity. Reliable perturbation prediction requires causal grounding that distinguishes intervention-associated responses from systematic variation and constrains predictions through regulatory relationships consistent with the intervention.

Generalizing this principle to unseen perturbations requires models to capture the biological context that determines how an intervention is translated into a cellular response. We reasoned that this context can be organized around three fundamental questions: where the cell is when the perturbation occurs, what the perturbed gene does and what it regulates. These correspond to the initial cellular state, the functional identity of the perturbed gene and its causal regulatory context. The same perturbation can produce different responses across cellular states, whereas functional knowledge of the perturbed gene provides information that can be shared across interventions. Regulatory context further specifies the pathways through which perturbation effects may propagate. Existing approaches capture these determinants only partially. Regulatory networks provide structural priors, but networks inferred primarily from observational data can conflate regulatory relationships with indirect associations, particularly in sparse and noisy single-cell data. Conversely, biomedical language models and single-cell foundation models encode rich knowledge of gene function and cellular context^11,12^, but do not explicitly specify the regulatory relationships through which interventions propagate. Integrating cellular state, gene function and causal regulatory context into a unified intervention representation therefore provides a principled basis for generalizing beyond observed perturbations while retaining biological specificity.

Understanding what determines a perturbation response, however, addresses only part of the problem. A predictive model must also represent how the response unfolds. Most single-cell perturbation experiments provide discrete observations before and after intervention, encouraging computational models to formulate perturbation prediction as a static transformation between transcriptional endpoints. Biological responses instead emerge through coordinated changes in regulatory activity that continuously reshape cellular state. Endpoint-based prediction discards this transition structure and provides limited information about how an intervention redirects cells from their initial states towards perturbed phenotypes. A more natural formulation is therefore to represent perturbation responses as continuous state transitions over the cellular expression manifold, allowing the response endpoint and the state evolution leading to it to be modelled within a common framework^13^. Continuous-time generative models provide a natural formalism for learning such transitions^14^, but inferring stable and expressive dynamics from sparse, noisy and high-dimensional single-cell measurements remains challenging^15^. These considerations motivate a framework in which biologically grounded intervention representations condition continuous generative dynamics, connecting what determines a perturbation response with how that response reshapes cellular state.

Here, we introduce CARD (CAusal Representation and cell Dynamics), a generative framework for generalizable cellular perturbation prediction that couples causal regulatory representation with continuous dynamics. CARD reframes perturbation prediction as an intervention-modelling problem in which reliable prediction requires not only accurate reconstruction of perturbed states, but also specificity to the intervention being modelled. To achieve this, CARD represents each perturbation through three complementary biological determinants: the initial cellular state, the functional semantics of perturbed genes and their local causal regulatory context (Fig. 1a). This perturbation-specific representation conditions a rectified-flow model that learns continuous dynamics from unperturbed to perturbed cellular states, thereby unifying intervention context and state evolution within a single generative framework. Across five single-cell perturbation benchmarks, CARD consistently outperformed established approaches for single-gene, dual-gene and previously unseen perturbations. Importantly, CARD preferentially recovered perturbation-specific responses robust to systematic variation across cellular states and substantially reduced false-positive predictions, demonstrating an advantage beyond reconstruction accuracy alone. CARD further modelled disease-associated state transitions and prioritized candidate regulators in pancreatic β cells, while knowledge learned exclusively from genetic perturbations generalized to drug-induced transcriptional responses through drug-associated gene proxies. Together, these results establish a general modelling principle for predictive virtual cells: reliable generalization across interventions requires representations that preserve intervention specificity and dynamics that capture how interventions reshape cellular state.

**Fig 1.**
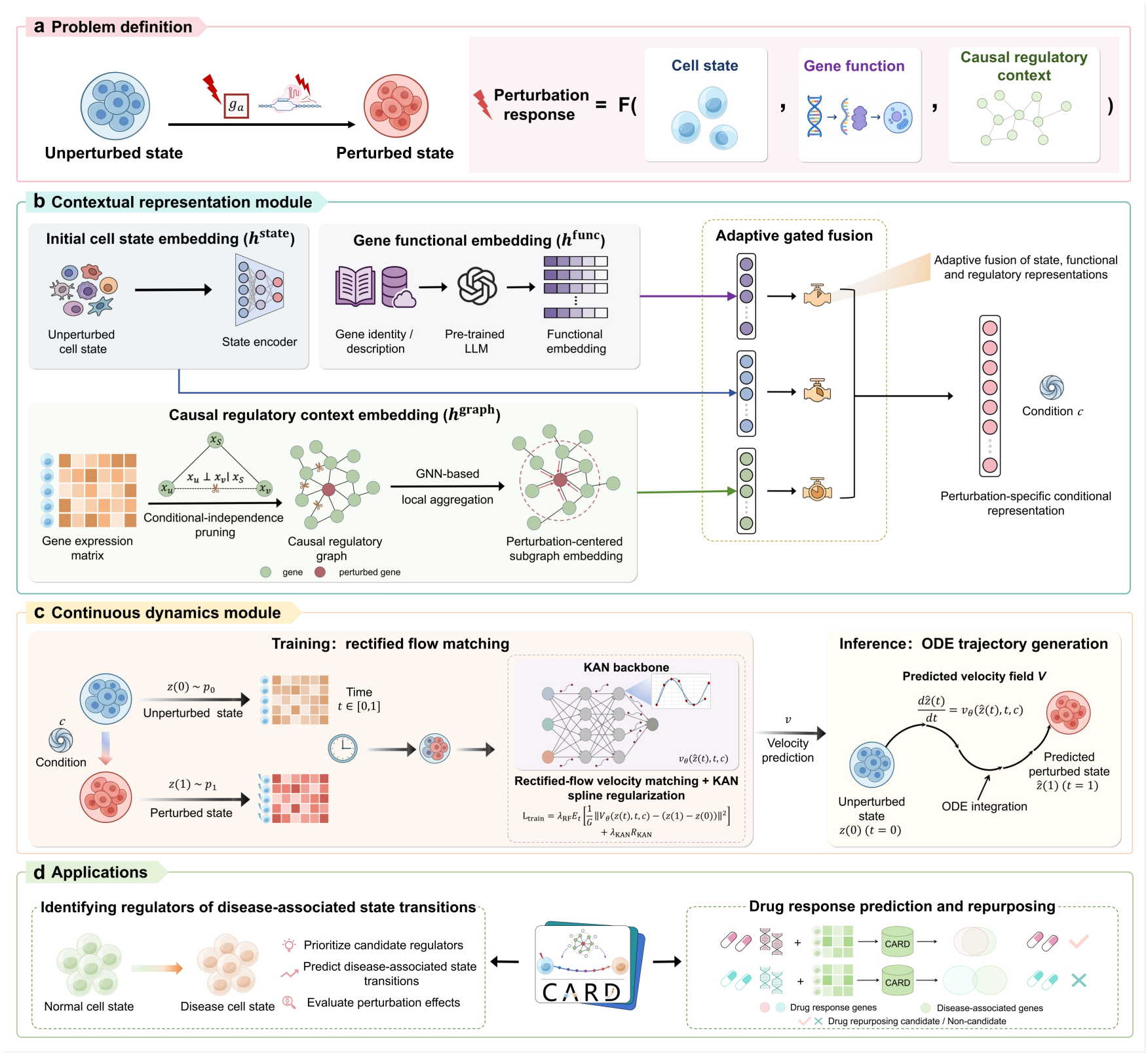
Overview of the CARD framework. **a**, Problem formulation of perturbation-response prediction, defining perturbation effect as a function of cell state, causal regulation, and gene function. **b**, Contextual representation module, comprising initial cell-state embedding, gene functional embedding, and causal regulatory context embedding. An adaptive gated fusion performs dynamic weighted fusion to output intervention-tailored conditional context vectors. **c**, Continuous dynamics module. Rectified flow matching trains a KAN-based velocity network; an ODE solver generates state trajectories at inference for perturbed-state prediction. **d**, Schematic of CARD downstream use-cases: identifying drivers of cell-state transitions, drug-response prediction and drug repurposing.

## Results

### Overview of the CARD framework

CARD is designed to predict perturbation-induced transcriptional responses by integrating three biological determinants of an intervention, namely the initial cellular state, the functional identity of the perturbed genes and their local causal regulatory context, within a continuous generative framework. Given an unperturbed single-cell expression profile and a target perturbation, CARD predicts the corresponding post-perturbation transcriptional state while modelling the continuous transition between the two states. The framework consists of two major components: contextual representation of the intervention and continuous dynamical transport of cellular states.

The contextual representation module constructs complementary representations that encode where the cell is, what the perturbed genes do, and what they regulate (Fig. 1b). First, a state encoder maps the unperturbed expression profile to an initial cell state embedding *h*^state^, preserving the transcriptional context in which the intervention occurs. In parallel, a pretrained language model^11^ encodes functional information about about the perturbed genes into a gene functional embedding *h*^func^. For dual-gene perturbations, gene-level functional embeddings are integrated to characterize the joint intervention. To represent the local regulatory context, CARD constructs a causal skeleton from an initial co-expression network by applying conditional independence tests to remove associations that can be explained by other measured variables. A graph neural network then propagates information over the resulting graph, followed by perturbation-centered aggregation across each target gene and its first-order neighbors to obtain a causal regulatory context embedding *h*^graph^. This representation captures the local regulatory neighborhood associated with the specified intervention. Subsequently, three embeddings are adaptively integrated through a gated attention mechanism to produce a perturbation-specific conditional representation, c, while adapting the contribution of each information source to the cellular context and perturbation under consideration.

The continuous dynamics module models the transition from the unperturbed to the perturbed transcriptional state as a continuous transport process governed by an ordinary differential equation (ODE)^16^ (Fig. 1c). Let *z*(0) denote an unperturbed expression state and *z*(1) its corresponding experimentally observed perturbed state. During training, CARD samples (*t* ∈ [0,1]) and constructs an intermediate state *z*(*t*) along the Rectified Flow transport path connecting *z*(0) and *z*(1). Importantly, this path represents a learned transcriptional transition between paired cellular states rather than a longitudinal trajectory measured repeatedly from the same cell. A KAN-parameterized^17^ conditional velocity field 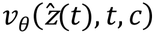, receives the intermediate state, transition coordinate, and intervention context and learns the transport direction connecting the two transcriptional distributions. The perturbation-specific conditional representation *c*, specifies the perturbation and its cellular context, whereas *z*(*t*) and *t* specify the current state and position along the transport process. At inference, an observed unperturbed cell provides the initial condition *z*(0). CARD constructs the contextual representation of the specified intervention and numerically integrates the learned velocity field from *t* = 0 to *t* = 1, yielding the predicted post-perturbation state 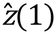 . Because the transport dynamics are conditioned on representations of initial cell state, gene function, and causal regulatory context rather than restricted to perturbations observed during training, CARD can generalize the learned response landscape to unseen and dual-gene interventions. This formulation further enables downstream applications in which simulated perturbations are used to identify candidate regulators of cellular state transitions and to predict drug-induced responses through drug–target mappings (Fig. 1d).

### CARD accurately predicts and generalizes perturbation responses across genetic contexts

A central requirement for perturbation modelling is to predict transcriptional responses that are both quantitatively accurate and specific to the genetic intervention across diverse cellular contexts. We therefore examined CARD’s ability to reliably recover perturbation-induced expression changes across datasets differing in cell type, perturbation scale, and transcriptional background. We benchmarked CARD against four established approaches, CPA, GEARS, BioLord, and CellOracle-GRN^18^, using the Adamson^19^, Dixit^20^, K562^21^, RPE1^21^, and Norman^22^ Perturb-seq datasets (Supplementary Table 1 and Supplementary Note 1) under five random seeds. Performance was evaluated using complementary metrics that quantify prediction error, transcriptomic concordance, and regulatory direction, including normalized mean squared error (NMSE), Pearson correlation, Pearson delta, and the fraction of incorrectly predicted directions (Supplementary Note 2). Because most genes exhibit little expression change following a given perturbation, transcriptome-wide metrics can be dominated by non-responsive genes and therefore underestimate errors in the perturbation-specific signal. We consequently focused our primary evaluation on the top-20 differentially expressed genes (DEGs) for each perturbation, while retaining whole-transcriptome metrics as a complementary measure of global expression fidelity^10^.

CARD consistently recovered single-gene perturbation responses with high accuracy across all four datasets, with particularly clear advantages on the larger K562 and RPE1 screens (Fig. 2a–c and Supplementary Fig. 1). For the top-20 DEGs, CARD achieved an NMSE of 0.67 on K562, compared with 0.71 for both GEARS and BioLord, 0.96 for CPA and 1.28 for CellOracle-GRN (Fig. 2a). On RPE1, CARD similarly achieved the lowest NMSE of 0.56, improving upon GEARS (0.60), BioLord (0.76), CPA (0.96) and CellOracle-GRN (1.13). CARD simultaneously preserved the broader transcriptional structure of perturbed cells, reaching Pearson correlations of 0.92, 0.95, and 0.96 between predicted and observed post-perturbation profiles on K562, Dixit, and Adamson, respectively (Fig. 2b). On RPE1, CARD remained competitive with a correlation of 0.69. Together, these results indicate that CARD captures perturbation-responsive expression changes without compromising reconstruction of the global perturbed transcriptional state.

**Fig 2.**
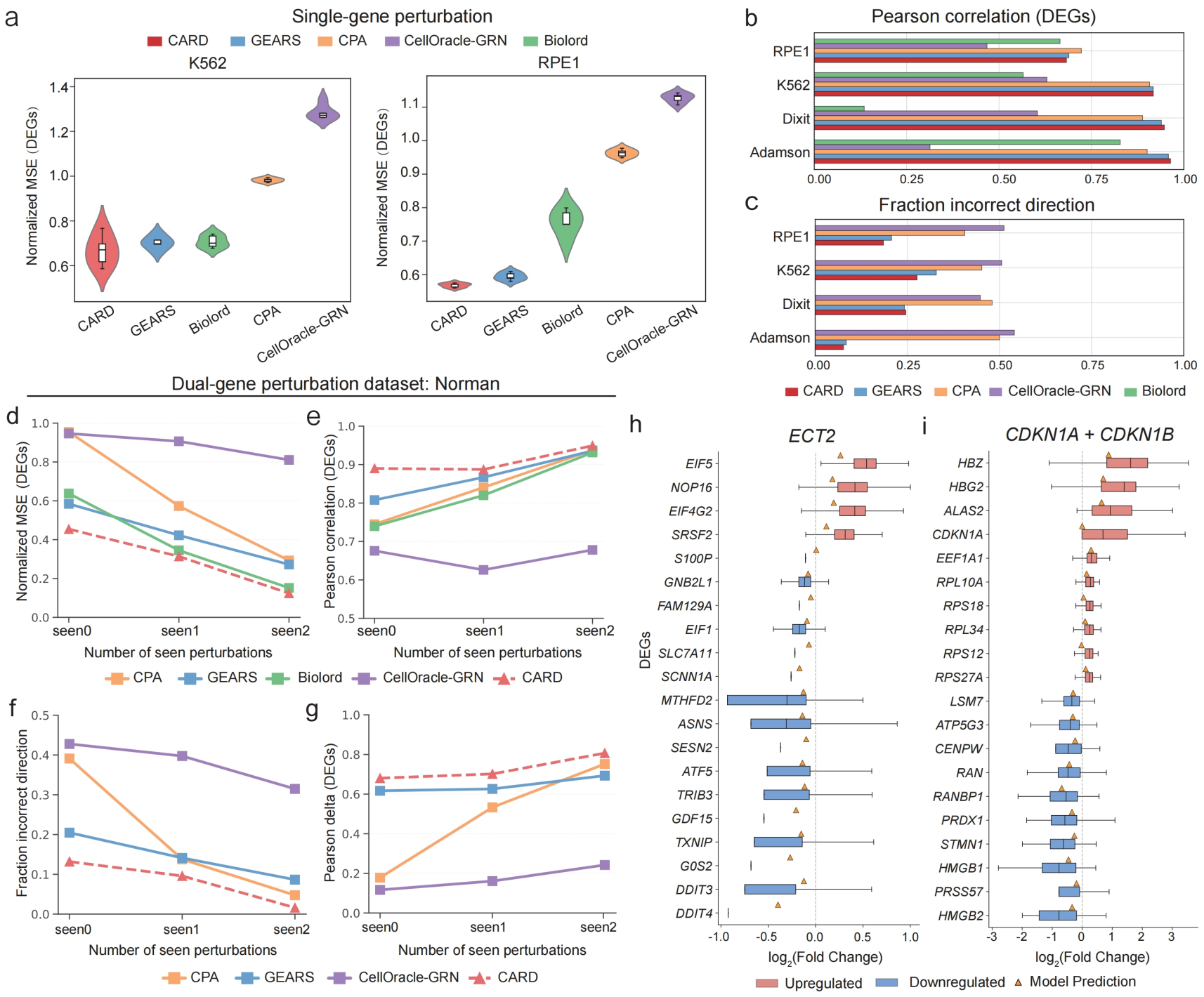
CARD performance on single- and dual-gene perturbation prediction. **a–c**, For single-gene perturbations across K562, RPE1, Dixit, and Adamson datasets, shown are CARD results alongside GEARS, Biolord, CPA, and CellOracle-GRN on the DEGs, with metrics including Normalized MSE, Pearson correlation, and direction accuracy. **d–g**, For Norman dual-gene perturbations, displayed are CARD outputs under seen0/seen1/seen2 settings and baseline comparisons on Normalized MSE, Pearson correlation, fraction of incorrect direction, and Pearson delta. **h, i**, Predicted versus ground-truth log_2_ (fold change) for representative single- and dual-gene perturbations for the top-20 DEGs, comparing CARD predictions with measured expression changes.

We next examined another aspect of response fidelity: whether CARD could recover not only the magnitude of transcriptional changes, but also their regulatory direction. This distinction is important because a prediction that reverses an experimentally observed activation or repression may appear quantitatively close while implying an incorrect biological response. Across the top-20 DEGs, CARD consistently maintained low fractions of incorrectly predicted directions, with values of 0.19 on RPE1, 0.28 on K562, 0.24 on Dixit, and 0.08 on Adamson (Fig. 2c). These values were lower than or comparable to those of GEARS and substantially below those of CPA and CellOracle-GRN. Thus, CARD preserved both the magnitude and directionality of perturbation-induced transcriptional responses across distinct cellular contexts.

With the performance for single-gene interventions established, we next tested CARD’s ability to generalize to the substantially more challenging setting of dual-gene perturbations. Such prediction requires a model to infer the joint transcriptional consequence of multiple interventions, including combinations that are not explicitly represented during training. Using the Norman dataset (Supplementary Table 1 and Supplementary Note 1), we stratified dual-gene perturbations according to whether their constituent perturbations were represented during training into fully unseen (combo_seen0), partially seen (combo_seen1), and fully seen (combo_seen2) settings. CARD maintained strong performance across all three categories, with its relative advantage becoming most pronounced as the degree of perturbation novelty increased (Fig. 2d–g). The fully unseen combo_seen0 setting provided the most stringent test of this generalization capacity. Here, CARD achieved a median NMSE of approximately 0.42 for the top-20 DEGs, whereas CPA and CellOracle-GRN exhibited errors exceeding 0.95 (Fig. 2d). CARD also preserved the direction of transcriptional responses in this setting, with an incorrect-direction fraction of 0.13 compared with 0.39 for CPA (Fig. 2f). Consistently strong Pearson correlation and Pearson delta values provided complementary evidence that CARD retained both global transcriptional concordance and perturbation-specific response fidelity for unseen gene combinations (Fig. 2e, g). The increasing advantage of CARD as perturbations became less represented during training suggests that its predictions are not restricted to reproducing perturbation-specific expression patterns encountered in the training data. Instead, CARD can compose information about cellular state, gene function, and regulatory context to infer responses to previously unseen genetic combinations.

Representative perturbations further confirmed these aggregate trends at the level of individual responses. For *ECT2* perturbation in the Dixit dataset, CARD closely reproduced the experimentally observed expression changes across responsive genes, preserving both response magnitude and regulatory direction (Fig. 2h and Supplementary Fig. 2). Similarly, for the combined perturbation of *CDKN1A* and *CDKN1B* in the Norman dataset, CARD accurately recovered both upregulated and downregulated responses among the leading DEGs (Fig. 2i). These examples illustrate that the performance observed across benchmark datasets translates into faithful reconstruction of individual perturbation-response profiles.

Together, these results establish the accuracy and generalizability of CARD across both single-gene and dual-gene perturbations, as well as previously unseen interventions. Its performance extends beyond global transcriptomic changes and regulatory direction of perturbation-responsive genes. These properties provide the predictive foundation for examining whether CARD can further distinguish genuine perturbation-induced responses from systematic variation and thereby support reliable biological inference.

### CARD distinguishes perturbation-specific responses from systematic variation

High predictive accuracy does not necessarily imply that a model has learned perturbation-specific effects, because transcriptional responses measured in single cells can be confounded by systematic sources of variation (Supplementary Note 3). We therefore evaluated CARD’s ability to distinguish responses consistently associated with a genetic intervention from transcriptional variation driven by cell state. We focused on cell-cycle heterogeneity, a major source of structured variation in single-cell transcriptomes, and assigned 68,603 cells from the Adamson dataset to G0/G1, S, or G2/M phases using established cell-cycle scoring procedures^23^.

Cell-cycle state substantially influenced the transcriptional profiles observed under the same perturbation (Fig. 3a). For *PSMD4* perturbation, expression patterns differed across cell-cycle phases even in unperturbed cells^24^, and responsive genes including *GINS2* and *CDC45* retained pronounced phase-dependent variation after perturbation^25^. Moreover, cells receiving the same perturbation were unevenly distributed across cell-cycle phases, further coupling perturbation-associated profiles to cell-cycle composition. Consistently, differential expression analysis within individual phases revealed substantial phase-specific responses (Fig. 3b). For *CARS* perturbation, 891, 893, and 799 DEGs were identified in G0/G1, S, and G2/M cells, respectively, whereas only 452 were shared across all three phases. Similar patterns were observed for *EIF2S1* and *HSPA9*, indicating that cell-cycle heterogeneity can substantially influence apparent perturbation responses.

**Fig 3.**
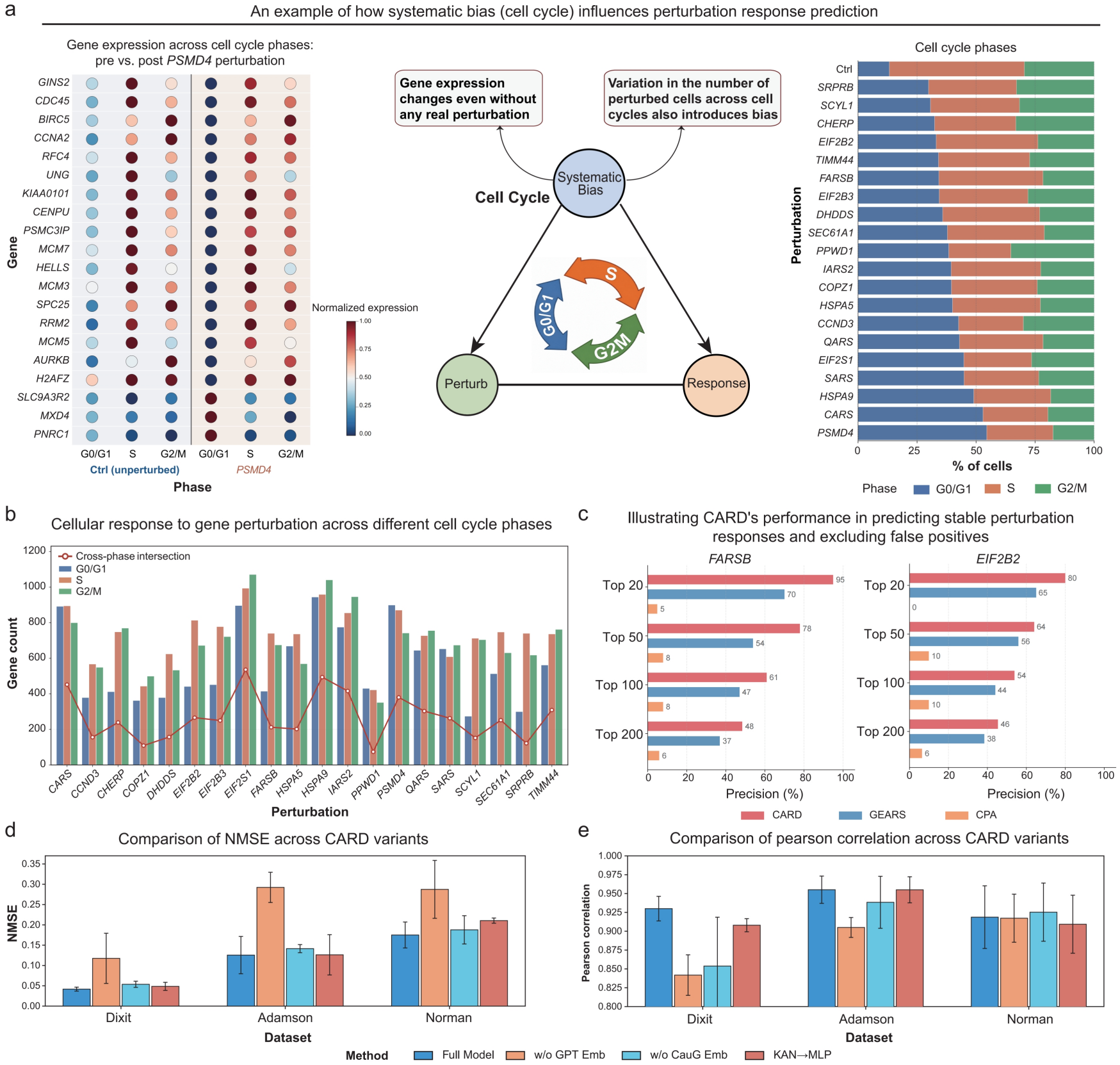
Systematic bias (cell cycle) reduction analysis of CARD and ablation analysis. **a**, Visual and schematic overview of cell-cycle-related bias in perturbation-response prediction, including gene-expression heatmaps for control/*PSMD4* perturbation, a bias conceptual diagram, and stacked bar plots of cell-cycle phase composition per perturbation. **b**, Counts of phase-specific and cross-phase intersecting DEGs across perturbations grouped by cell-cycle phase. **c**, Performance of CARD, GEARS and CPA in predicting stable perturbation responses and excluding false positives. Precision is reported at top-20/50/100/200 candidate-gene cut-offs for *FARSB* and *EIF2B2* perturbations. **d**,**e**, Ablation benchmark across Dixit, Adamson, and Norman datasets. Mean NMSE (d) and Pearson correlation (e) of full CARD and its ablated variants over three random seeds.

We next evaluated the extent to which CARD preferentially recovered perturbation responses that remained consistent across cell-cycle states. We defined cell-cycle-independent response genes (CCIRGs) as genes that were differentially expressed across all three cell-cycle phases with concordant regulatory direction and used them as a stringent reference for perturbation-specific responses (Fig. 3c and Supplementary Note 3). Model performance was evaluated from two complementary perspectives: precision, defined as the fraction of genes with the largest predicted expression changes that matched CCIRGs in both identity and direction, and capture rate, defined as the fraction of CCIRGs recovered with the correct direction using the same DEG threshold applied to define CCIRGs. For two representative held-out perturbations, *FARSB* and *EIF2B2*, CARD achieved top-20 precisions of 95% (19/20) and 80% (16/20), respectively, compared with 70% and 65% for GEARS and 5% and 0% for CPA (Fig. 3c). This advantage was consistently observed across different top-k cutoffs and five independently generated train–test splits (Supplementary Fig. 3), indicating that the improvement was not specific to a particular data partition. CARD also recovered 85.4% of CCIRGs with concordant direction, compared with 66.2% for GEARS and 2.8% for CPA. Together, these results show that CARD not only enriches stable, directionally consistent responses among its strongest predictions, but also recovers a larger fraction of cell-cycle-independent responses, supporting its ability to distinguish perturbation-specific signals from systematic variation.

Moreover, to determine which components contribute to CARD’s performance improvement, we performed ablation analyses on the Adamson, Dixit, and Norman datasets (Fig. 3d,e). We compared the complete CARD framework with variants lacking pretrained gene-semantic embeddings (w/o GPT Emb), lacking local causal graph guidance (w/o CauG) (Supplementary Fig. 4 and 5), or replacing the KAN-based velocity field with a conventional multilayer perceptron (KAN to MLP). Removing gene-semantic embeddings produced the largest overall deterioration, increasing NMSE by 132.7%, 181.3%, and 64.1% on Adamson, Dixit, and Norman, respectively, with corresponding decreases in Pearson correlation. This result highlights the importance of functional priors for perturbation-response prediction.

**Fig 4.**
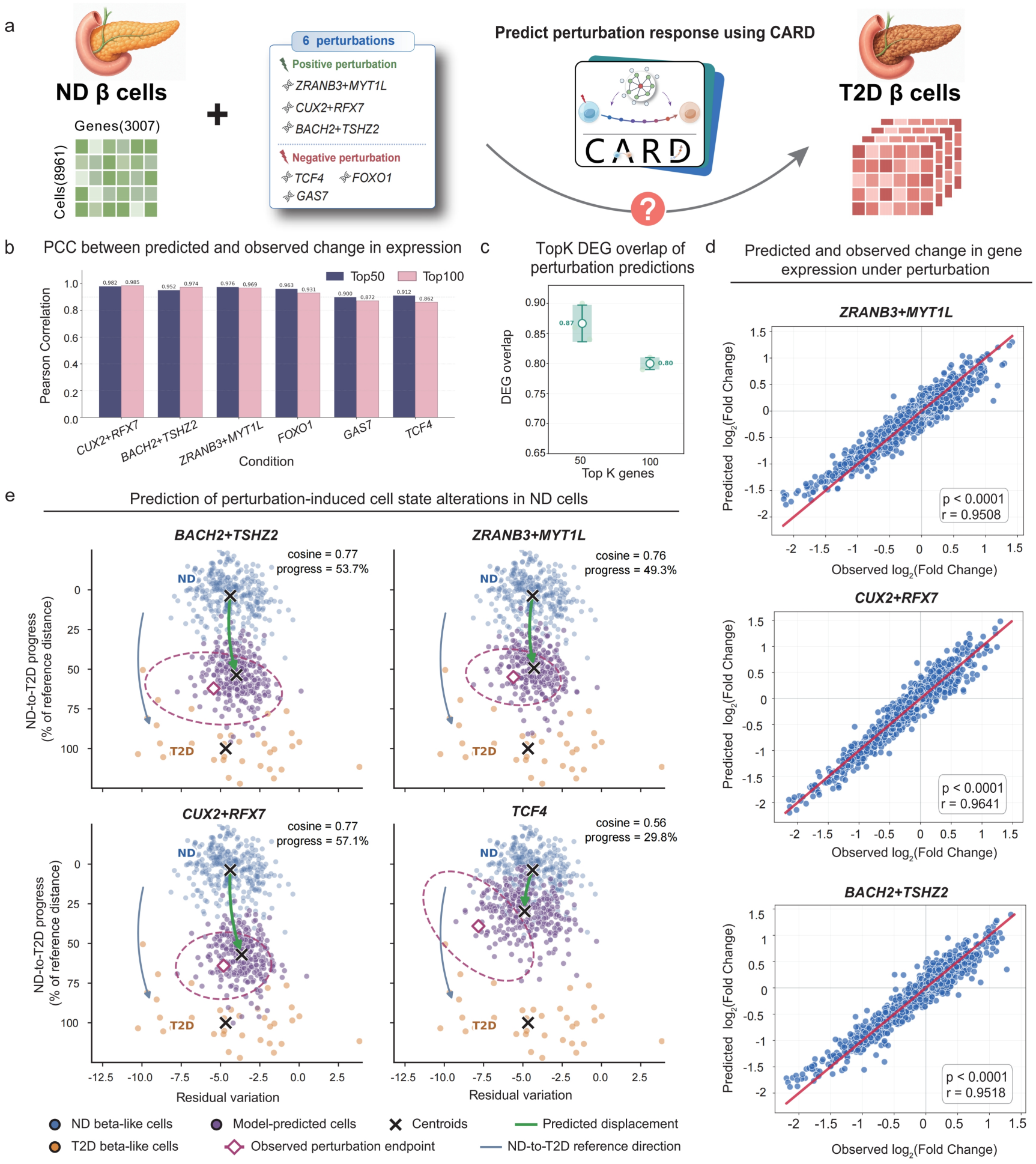
CARD prediction of perturbation-driven ND-to-T2D β-cell state transitions. **a**, Workflow schematic for CARD-based inference of T2D β-cell states from perturbed ND β-cells, with six curated perturbation conditions indicated. **b**, Pearson correlation between predicted and observed expression changes across six perturbations for top-50 and top-100 gene sets. **c**, Box plots of DEG overlap for perturbation predictions at top-50 and top-100 gene cut-offs. **d**, Scatter plots of genome-wide predicted against observed log_2_(fold change) for representative perturbations. **e**, Projections of perturbation-driven cell-state trajectories. Cosine similarity and progression metrics are annotated for each tested perturbation, with markers for cell populations, centroids, predicted cells and observed endpoints.

**Fig 5.**
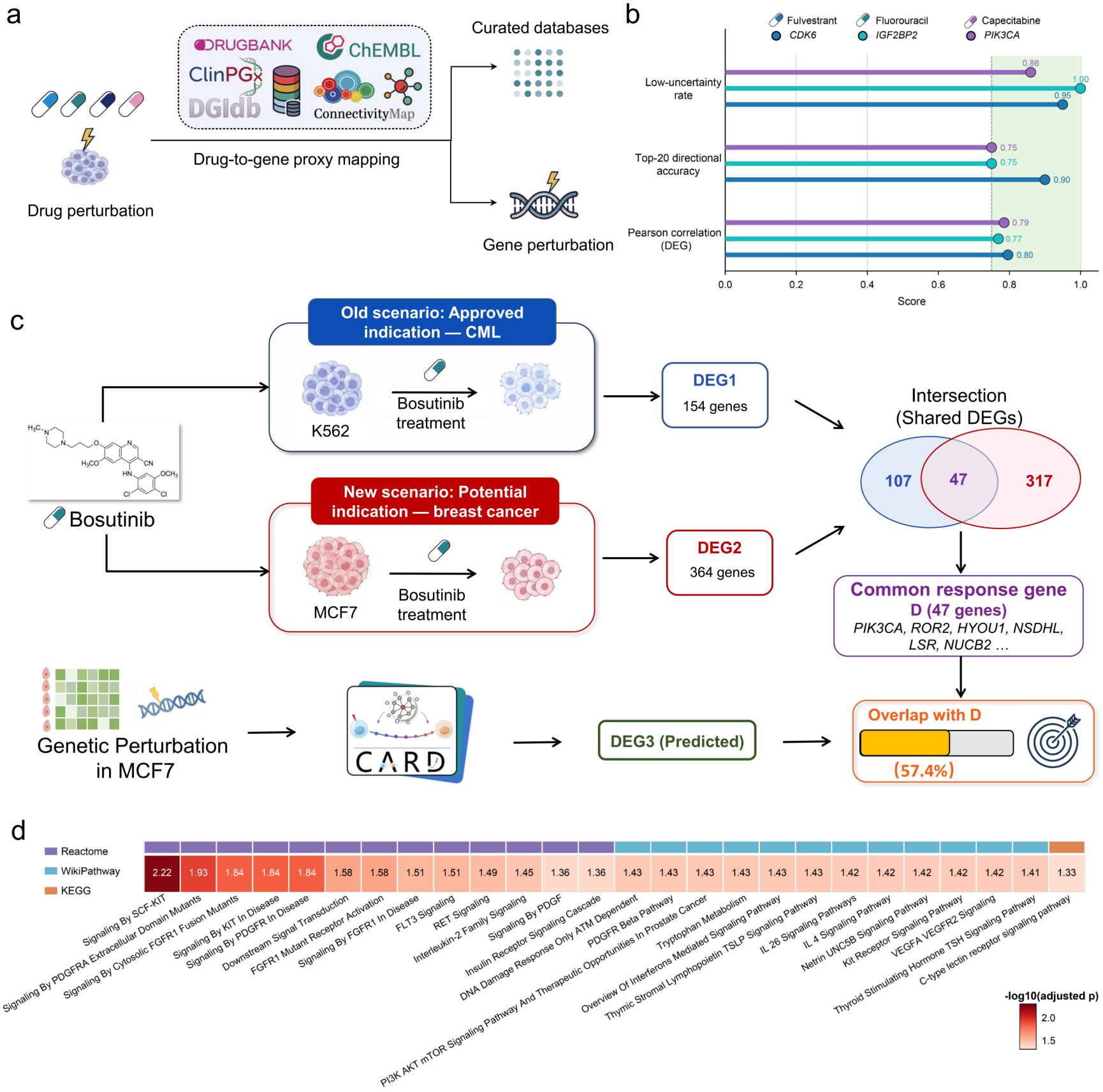
CARD enables drug response prediction and repurposing via target-proxy perturbations. **a**, Drug perturbations are mapped to gene perturbations using high-confidence targets from curated databases. **b**, CARD predicts transcriptional responses to Fulvestrant, Fluorouracil, and Capecitabine, evaluated by low-uncertainty rate, top-20 directional accuracy, and DEG Pearson correlation. **c**, Workflow and results of the Bosutinib repurposing case study. **d**, Pathway enrichment of shared DEGs across disease contexts, using Reactome, WikiPathway, and KEGG annotations.

Local causal regulatory context provided complementary information. Removing causal graph guidance increased NMSE by 28.5% on Dixit and reduced Pearson correlation from 0.93 to 0.85, with NMSE also increasing by 12.7% on Adamson and 7.3% on Norman. The KAN-to-MLP gap widened with perturbation complexity, indicating that the approximator’s expressivity matters most under intricate responses. Replacing KAN with an MLP had little effect on Adamson but progressively impaired performance on Dixit and Norman. On Norman, the MLP variant reached an NMSE of approximately 0.21 and reduced Pearson correlation from 0.919 to 0.909. These results indicate that gene semantics, regulatory context, and velocity-field approximator choice provide complementary contributions to CARD, with the KAN-based variant becoming particularly beneficial in more complex perturbation settings.

Together, these analyses show that CARD captures perturbation responses that remain stable across systematic cell-state variation, while its contextual, regulatory, and dynamical components jointly support predictive performance. This robustness provides a basis for using CARD to identify genetic regulators underlying biologically relevant cell-state transitions.

### CARD identifies regulators of pancreatic β-cell state transitions

Given that CARD generates robust perturbation-response predictions, we next investigated the extent to which these predictions could reveal regulators that drive disease-associated cell-state transitions. We focused on the transition of human pancreatic β cells from a non-diabetic (ND) to a type 2 diabetic (T2D) state, in which coordinated transcriptional reprogramming is thought to be governed by key regulatory factors^26,27^. We applied CARD to a published single-cell perturbation dataset comprising 8,961 ND β cells across six perturbation conditions and 287 T2D cells, harmonized over 3,007 shared genes^28^ (Fig. 4a and Supplementary Note 1). We used this setting to evaluate CARD’s ability to reproduce experimentally observed perturbation responses from an ND transcriptional background and to identify interventions predicted to shift cells towards a T2D-associated state^29^ (Supplementary Note 4).

We evaluated this capability in two stages. First, we assessed whether CARD could accurately predict the transcriptional responses of perturbations withheld from training. We then evaluated the ability of the resulting virtual cells to recapitulate disease-relevant state transitions and distinguish perturbations with different capacities to drive the ND-to-T2D transition. Based on previous experimental evidence^28^, the evaluation set included perturbations reported to promote the T2D-associated transition, which we defined as the positive set, together with weakly driving or non-driving perturbations as the negative set. The positive set included *ZRANB3*+*MYT1L, CUX2*+*RFX7, BACH2*+*TSHZ2*, whereas the negative set included *TCF4, FOXO1*, and *GAS7*^28^, which were nonetheless responsive to the perturbation. CARD applied these interventions to ND baseline cells to generate predicted post-perturbation profiles, which were compared with experimental observations using Log_2_ (Fold Change) Pearson correlation and top-K DEG overlap (Supplementary Note 2). This design therefore provided two complementary tests: reconstruction accuracy for unseen interventions and recovery of their known differences in disease-driving potential.

CARD accurately reconstructed the transcriptional consequences of perturbations withheld from training (Fig. 4b–d). Across the tested interventions, predicted expression changes showed strong agreement with experimental observations, with Pearson correlations exceeding 0.90. CARD achieved correlations of 0.951 for *ZRANB3*+*MYT1*L, 0.964 for *CUX2*+*RFX7* and 0.952 for *BACH2*+*TSHZ2* (Fig. 4d). Perturbation-responsive genes were also consistently recovered, with positive perturbations showing mean overlaps of approximately 0.87 and 0.80 between predicted and observed top-50 and top-100 DEGs, respectively (Fig. 4c). Genome-wide comparisons for representative *ZRANB3*+*MYT1L, CUX2*+*RFX7* and *BACH2*+*TSHZ2* perturbations further showed close agreement between predicted and observed expression changes (Fig. 4d). These results established that CARD could faithfully reconstruct disease-relevant transcriptional responses before their effects on cell-state transitions were examined (Supplementary Fig. 6).

We next evaluated the ability of these simulated responses to distinguish perturbations with different capacities to drive β cells towards the T2D-associated state. Predicted post-perturbation profiles were projected into a joint state space defined by ND and T2D cells, and each transition was evaluated relative to the disease direction connecting the ND and T2D centroids (Fig. 4e). We quantified the alignment and magnitude of each perturbation-induced transition using cosine similarity to the disease direction and progression scores from the initial ND state, respectively. Perturbations in the positive set consistently produced stronger and more disease-aligned state shifts than those in the negative set, demonstrating that CARD recovered their experimentally established differences in disease-driving potential. Among the positive perturbations, *CUX2*+*RFX7* produced the strongest transition, with a cosine similarity of 0.77 and a progression score of 57.1%. Its predicted trajectory originated within the ND state space and progressed towards the T2D-associated region (Fig. 4e). Similar disease-directed transitions were observed for *BACH2*+*TSHZ2* and *ZRANB3*+*MYT1L*. By contrast, the negative perturbation *TCF4* produced a substantially weaker shift, with a cosine similarity of 0.56 and a progression score of 29.8%, and its predicted trajectory remained distant from the core T2D region. These contrasting trajectories illustrate how CARD can translate perturbation-specific transcriptional responses into quantitative estimates of disease-directed cell-state change (Supplementary Fig. 7).

Together, these results show that CARD extends beyond accurate perturbation-response prediction to distinguish genetic interventions according to their capacity to redirect cellular states along a disease-associated transition. By linking virtual perturbations to continuous state-space transitions, CARD provides a framework for prioritizing candidate regulators of pathological cell-state changes.

### CARD generalizes genetic perturbation modelling to pharmacological responses and drug repurposing

With CARD’s ability to model genetic interventions validated, we next sought to determine whether perturbation knowledge learned at the gene level could transfer to pharmacological responses. Many drugs are linked to genes that mediate, modulate, or otherwise associate with their cellular effects, providing a potential bridge between genetic and chemical perturbations. We therefore developed a target-proxy strategy that represents a drug through its high-confidence drug-associated target curated from CMAP^30^, DGIdb^31^, ChEMBL^32^, DrugBank^33^, and PharmGKB^34^ (Supplementary Note 5), and evaluated the resulting predictions against experimentally measured drug responses from the sci-Plex dataset^35^ (Fig. 5a and Supplementary Note 1). Importantly, as CARD was trained exclusively on genetic perturbations and had no exposure to drug-induced transcriptional profiles or chemical structures, we further tested whether the response patterns learned from genetic interventions could transfer to pharmacological response prediction.

We first evaluated this cross-modal transfer using Fulvestrant, Capecitabine, and Fluorouracil in MCF7 cells. CARD simulated perturbations of their associated target proxies and predicted the resulting transcriptional states, which were compared with experimentally observed drug responses using DEG-level Pearson correlation, directional accuracy among the top-20 DEGs, and the fraction of low-uncertainty predictions (Fig. 5b and Supplementary Note 6). Using *CDK6* as a target proxy for Fulvestrant, CARD achieved a Pearson correlation of 0.80, a directional accuracy of 0.90, and a low-uncertainty rate of 0.95. Simulations using *PIK3CA* for Capecitabine and *IGF2BP2* for Fluorouracil showed similarly consistent agreement with their corresponding drug-induced responses. Thus, CARD could transfer response patterns learned from genetic perturbations to pharmacological interventions through drug-associated gene proxies, despite having never been trained on chemical perturbation data. Armed with this genetic-to-pharmacological transfer, we next turned to whether it could support drug repurposing across disease contexts. We focused on Bosutinib, a Src/Abl tyrosine kinase inhibitor primarily used for the treatment of chronic myeloid leukemia (CML)^36^ but also reported to exert anti-proliferative effects in MCF7 breast cancer cells^37,38^. We reasoned that if CARD could reconstruct the Bosutinib-associated transcriptional response in breast cancer cells using only genetic perturbation knowledge, it could provide a functional basis for evaluating the activity of an established drug in a new disease context.

By comparing transcriptional profiles before and after treatment, we found that Bosutinib induced 154 DEGs in K562 CML cells and 364 DEGs in MCF7 breast cancer cells, with 47 genes shared between the two responses (Fig. 5c). We used *EIF4G1*, a Bosutinib-associated gene, as a genetic proxy and applied CARD to simulate its perturbation in the MCF7 context. The resulting in silico profile recovered 27 of the 47 shared Bosutinib-responsive genes, corresponding to 57.4% of the cross-context transcriptional signature. Notably, this response was reconstructed without chemical structures, compound-specific descriptors, or pharmacological training data. These results suggest that genetic perturbation modelling can recover a substantial component of the transcriptional program associated with the activity of an established drug in a distinct disease context. Besides, the recovered signature included several genes implicated in breast cancer biology, including *PIK3CA*^39^, *ROR2*^40^, *HYOU1*^41^, *NSDHL*^42^, *LSR*^43^, and *NUCB2*^44^. Pathway enrichment further associated the predicted response with SCF-KIT signaling, disease-associated PDGFR signaling, and ATM-dependent DNA damage response programs (Fig. 5d), indicating that CARD recovered biologically coherent processes associated with the Bosutinib response in MCF7 cells. Together with its reported anti-proliferative activity in breast cancer cells, these findings illustrate how CARD can connect gene-level perturbation knowledge to drug-induced cellular responses and provide transcriptomic evidence for evaluating potential drug repurposing opportunities.

These analyses establish that CARD enables transferring genetic perturbation knowledge to pharmacological response prediction and extending this transfer across disease contexts to evaluate drug repurposing hypotheses. By representing pharmacological interventions through drug-associated gene proxies, CARD provides a scalable framework for linking genetic perturbation modelling with virtual drug screening and repurposing.

## Discussion

Predictive modelling of cellular responses is becoming a central objective of virtual-cell research, yet accurate endpoint prediction alone is insufficient for distinguishing perturbation-specific effects from systematic variation or for resolving how cellular states change under intervention. Here, we introduced CARD, a generative framework that integrates contextual representation with continuous dynamics to model cellular responses to genetic perturbations. CARD accurately predicted single-gene, dual-gene, and previously unseen perturbations, while preferentially recovering responses that remained stable across systematic cell-state variation. These capabilities further enabled the identification of regulators underlying disease-associated state transitions and the transfer of genetic perturbation knowledge to pharmacological response prediction. Together, our results position CARD as a step towards virtual-cell models that move beyond endpoint reconstruction towards biologically grounded and intervention-oriented prediction.A central challenge for such models is the sparsity of experimentally observed perturbations relative to the enormous space of possible interventions. Generalization beyond measured perturbations therefore requires models to infer responses from biological principles that can be shared across interventions rather than relying solely on statistical associations in the training data. CARD addresses this challenge by grounding perturbation responses in three complementary determinants: where the cell is, what the perturbed gene does, and what it regulates. The initial cellular state defines the context in which an intervention occurs, gene functional semantics provide transferable knowledge about perturbation identity, and local causal subgraphs constrain how its effects propagate through the regulatory network. Ablation analyses supported the complementary contributions of these representations, whereas the cell-cycle analysis showed that CARD preferentially retained responses shared across cellular states while suppressing phase-dependent variation. Although cross-state consistency alone does not establish causality, these results indicate that CARD is less susceptible to systematic cell-state variation when identifying perturbation-specific responses. More broadly, our findings highlight the importance of evaluating perturbation models not only by reconstruction accuracy, but also by their ability to distinguish intervention-specific effects from systematic variation.

A further distinction of CARD lies in modelling perturbation responses as continuous transitions between cellular states rather than static endpoint mappings. Conditional rectified flow defines a continuous transport process from unperturbed to perturbed transcriptional states, with the dynamics conditioned on cellular and regulatory context. This formulation connects molecular response prediction with the modelling of cell-state transitions, allowing perturbations to be evaluated not only by their endpoint expression profiles but also by how they redirect cellular states. In pancreatic β cells, this enabled candidate regulators to be prioritized according to the direction and magnitude of their predicted shifts from the ND state towards a T2D-associated state. Importantly, these inferred paths represent modelled transcriptional transitions rather than experimentally observed temporal trajectories. Longitudinal measurements, lineage tracing and temporally resolved perturbation experiments will therefore be important for determining the extent to which these inferred transitions reflect biological dynamics.

Beyond genetic interventions, the transfer of perturbation knowledge across intervention modalities expands the potential scope of CARD towards pharmacological applications. Despite being trained exclusively on genetic perturbations, CARD recovered drug-induced transcriptional responses by representing pharmacological interventions through drug-associated gene proxies, supporting the transfer of learned response patterns from genetic to chemical perturbations. The Bosutinib analysis further provided a retrospective proof of concept for drug repurposing, showing that genetic simulation in MCF7 cells recovered a substantial component of the transcriptional response associated with Bosutinib treatment. This approach is complementary to, rather than a substitute for, explicit modelling of chemical structure, pharmacodynamics and polypharmacology, and drug-associated genes should not be interpreted as direct molecular targets. Integrating functional perturbation knowledge with chemical representations, dose-dependent effects and drug-specific mechanisms could therefore provide a more comprehensive basis for future virtual drug screening and repurposing.

Several limitations point to important directions for future development. First, CARD currently models perturbation responses within predefined cellular contexts and may therefore have limited generalizability to unseen cell types, tissues, or microenvironments. Separating regulatory structures conserved across contexts from context-specific response dynamics may improve transfer to new biological systems. Second, the causal subgraphs used by CARD provide regulatory constraints rather than complete causal mechanisms and remain limited by incomplete network coverage and sparse interventions. More comprehensive perturbation datasets, paired multi-omic measurements such as transcriptomic and chromatin-accessibility profiles, and temporally resolved data could provide richer information for refining causal regulatory relationships. Third, CARD primarily models transcriptomic responses, whereas cellular phenotypes involve coordinated changes across multiple molecular layers. Extending CARD to multimodal perturbation data, together with prospective validation of predicted regulators and repurposing candidates, will be important for developing more comprehensive and experimentally testable models of cellular responses.

More broadly, our findings highlight a shift in virtual-cell modelling from reproducing observed cellular states towards predicting how cells respond to intervention. Achieving this goal will require models that generalize beyond experimentally observed perturbations while remaining robust to biological and technical variation. CARD represents a step in this direction by providing an intervention-oriented framework for predicting and interpreting cellular responses across genetic, disease, and pharmacological contexts.

## Methods

### Overview of CARD

CARD considers a single-cell perturbation dataset consisting of *N* constructed control-target examples 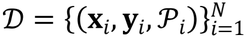, where **x**_*i*_ is the *G*-dimensional control expression profile, **y**_*i*_ is the observed post-perturbation expression profile and 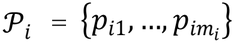 denotes the perturbation set for example *i*. Each *P*_*i*_ contains *m*_*i*_ perturbed-gene indices, where *m*_*i*_ = 0, 1, and 2 correspond to control, single-gene, and dual-gene conditions, respectively. For a perturbed example, **x**_*i*_ is randomly sampled from the control-cell population and computationally paired with an observed perturbed cell **y**_*i*_, whereas, for a control example, *P*_*i*_ = ∅ and **x**_*i*_ = **y**_*i*_. Thus, each pair does not represent longitudinal observations of the same cell. The goal of CARD is to learn a conditional mapping *F*_*θ*_ : ℝ^*G*^ × ℙ → ℝ^*G*^ that maps the input control profile and perturbation set to the predicted post-perturbation expression profile **ŷ**_*i*_.

Specifically, given **x**_*i*_ and *P*_*i*_, CARD first derives a perturbation-specific Causal Skeleton Graph Embedding from a causally constrained approximation to the undirected causal skeleton, a Function LLM Embedding from projected GenePT vectors, and a Cell State Embedding from the control profile. The Contextual Embedding Module provides these three representations to the Adaptive Gated Fusion, which integrates them into an intervention-specific condition vector. The Dynamical Transport Module then conditions a Kolmogorov-Arnold-network velocity field on this vector to model the transition from **x**_*i*_ to **y**_*i*_. The complete network is trained end-to-end using rectified-flow velocity matching and generates **ŷ**_*i*_ by integrating the learned velocity field from the input control profile.

### Contextual representation module

To represent the contextual determinants of perturbation responses, CARD constructs three *d*_*h*_-dimensional embeddings for example *i* : an initial cell state embedding 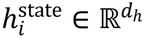, a gene functional embedding 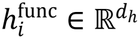, and a causal regulatory context embedding 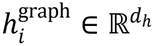 . The state embedding maps the input control expression profile into a shared latent space through a multilayer perceptron, the graph embedding summarizes the local graph neighbourhood of the perturbed genes, and the functional embedding encodes GenePT-derived gene-function information. The graph and functional embeddings depend only on *P*_*i*_, whereas the state embedding depends on **x**_*i*_ and retains example-specific basal transcriptional context. The three embeddings are concatenated to form the raw condition vector supplied to the Adaptive Gated Fusion.

### Initial cell state embedding

The cell state component encodes the sampled control profile *x*_*i*_, thereby retaining example-specific basal transcriptional context. A two-layer multilayer perceptron maps the expression profile to the shared latent space:

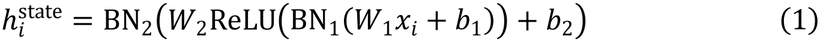

where *W*_1_, *W*_2_, *b*_1_ and *b*_2_ are learnable parameters, and BN_1_ and BN_2_ denote batch-normalization layers. The resulting embedding is denoted 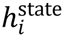 .

### Gene functional embedding

The functional component uses pretrained GenePT vectors as gene-function priors. Let *u*_*p*_ denote the GenePT vector for perturbed gene *p*. CARD applies the same trainable linear projection to each perturbed gene and combines the resulting representations additively:

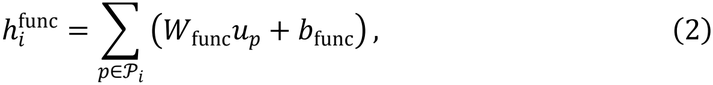

where *W*_func_ and *b*_func_ are shared across genes. For a control example, *P*_*i*_ = ∅ and the empty sum gives 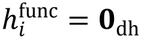 . For a single-gene perturbation *P*_*i*_ = {*p*_1_}, the representation is 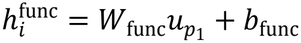 . For a dual-gene perturbation *P*_*i*_ = {*p*_1_, *p*_2_}, CARD uses the additive composition 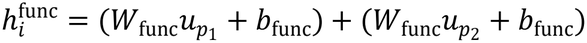 .

### Causal regulatory context embedding

CARD constructs a causally constrained gene graph from examples comprising both control and perturbation conditions. For each gene, an initial candidate set is formed by retaining its most strongly correlated neighbours above a prespecified threshold. For each candidate pair (*u, v*), CARD then tests conditional independence over a collection *C*_*uv*_ of small conditioning sets drawn from their shared neighbours.

During the skeleton-refinement step, a candidate edge is removed if the corresponding genes are conditionally independent given at least one tested conditioning set; otherwise, the edge is retained:

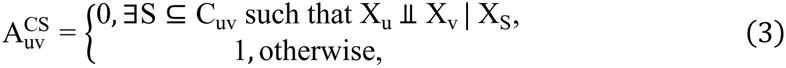

where *u* and *v* index genes, and *X*_*u*_ and *X*_*v*_ denote their expression random variables across the cells used for graph construction. *S* denotes a tested conditioning-gene set, *X*_*S*_ = (*X*_*s*_)_*s*∈*S*_ denotes the joint expression variables for the genes in *S*, and *C*_*uv*_ is the collection of conditioning sets examined for the pair (*u, v*). *A*^CS^ ∈ {0, 1}^*G*×*G*^ is the estimated adjacency matrix of the undirected causal skeleton, where the upright superscript CS denotes the causal skeleton. Thus, 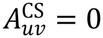 indicates deletion of the candidate edge {*u, v*}, whereas 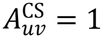 indicates that the edge is retained. The retained adjacencies represent candidate causal adjacencies rather than directed causal effects and are weighted by absolute Pearson correlation.

Each gene *g* is assigned a learnable base embedding *b*_*g*_ and a positional embedding. The activated base representation is 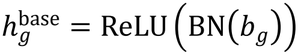 . To propagate information over the retained causal skeleton, CARD first converts the binary skeleton adjacency *A*^CS^ into a symmetric weighted adjacency matrix *A*^W^. For *u* ≠ *v*, its entries are defined as: 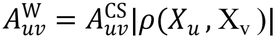, where *ρ*(*X*_*u*_, *X*_*v*_) is the Pearson correlation between genes *u* and *v* across the cells used for graph construction; diagonal entries of *A*^W^ are initially zero. Self-connections are subsequently added as *Ã* = *A*^W^ + *I*, and the corresponding degree matrix is defined by 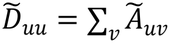 .

Let 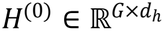 denote the initial matrix of learnable positional embeddings, with one row for each gene. At propagation layer *l*, the positional representations are updated as:

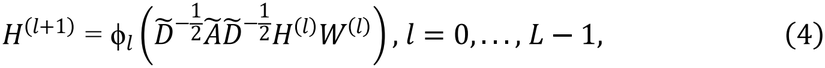

where *H*^(*l*)^ contains the positional representations at layer *l, W*^(*l*)^ is a trainable transformation matrix, and *ϕ*_*l*_ denotes the ReLU activation for *l* = 0, …, *L* − 2 and the identity mapping for the final layer *l* = *L* − 1 . The symmetrically normalized operator 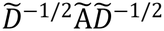 propagates information between genes connected in the estimated undirected causal skeleton. The matrices *Ã* and 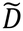 are fixed after graph construction and are not trainable model parameters.

After *L* propagation layers, let 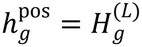 denote the final positional representation of gene *g*. The base and positional representations are combined as:

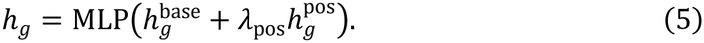

For a single-gene perturbation, CARD pools the final embedding of the perturbed gene with the embeddings of its first-order neighbours in the retained graph, assigning greater weight to the perturbed gene. For a dual-gene perturbation, the two local neighbourhood representations are computed separately and then averaged. For a control example, CARD uses the mean embedding across all genes. This procedure yields the perturbation-specific graph representation 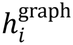 .

### Adaptive gated fusion

The adaptive gated fusion first concatenates the three contextual representations:

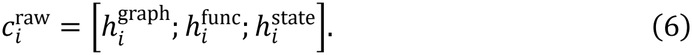

A two-layer network then predicts element-wise gates from the joint context:

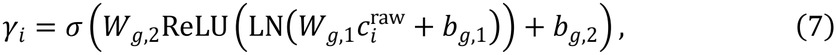

where 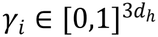 contains feature-wise gate values, and LN denotes layer normalization. A residual pathway preserves information from the ungated condition vector:

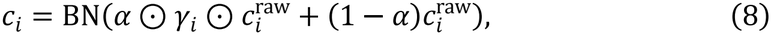

where *a* is a learnable scalar, *α* = *σ*(*a*) squashes it to the range (0,1), ensuring the residual weight is properly bounded; ⊙ denotes element-wise multiplication, and BN denotes batch normalization. The resulting condition vector *c*_*i*_ is subsequently supplied to the dynamical transport module.

### Continuous dynamics module

CARD represents the transition from the sampled control state *z*_*i*_(0) to the observed post-perturbation state *z*_*i*_(1) as a conditional rectified flow. During training, a time *t* is sampled uniformly from [0,1], and an intermediate expression state is constructed along the linear path:

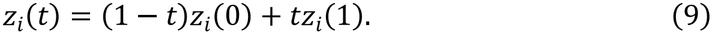

The target velocity along this path is *z*_*i*_(1) − *z*_*i*_(0). Conditioned on the intervention-specific vector *c*_*i*_, the velocity network *v*_*θ*_ is trained by velocity matching:

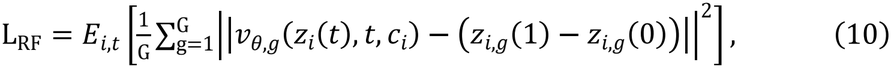

where *i* indexes the cell example, *t* ∈ Uniform(0,1) is the sampled time point, and *E*_*i,t*_ denotes the empirical expectation over randomly sampled cells and time points within each training mini-batch. The velocity network separately projects the current state, a sinusoidal embedding of *t*, and *c*_*i*_ into a shared hidden space. Its nonlinear trunk comprises KAN layers, with learned time and condition projections added after each layer. Each KAN transformation combines a SiLU-activated base pathway with a learnable B-spline pathway, and a final linear projection maps the hidden representation to a *G*-dimensional velocity. The output projection is initialized to zero to stabilize early training.

At inference, CARD initializes the trajectory from the sampled control profile and obtains the predicted terminal state by integrating the learned conditional velocity field:

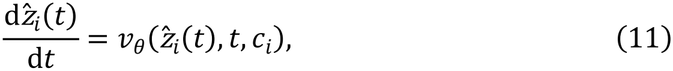

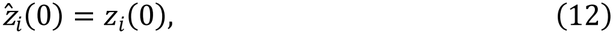

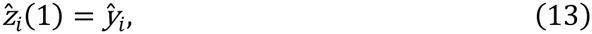

where 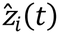 denotes the predicted trajectory, 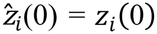 initializes the prediction from the observed control state, and 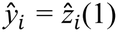 is the predicted post-perturbation state obtained by integration. The observed terminal state 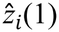 is used only during training as the prediction target and is not involved in inference. Reported predictions use fixed-step Euler integration from *t* = 0 to *t* = 1.

### Training objective and optimization

Parameter updates are driven by rectified-flow velocity matching together with regularization of the KAN spline coefficients. Let *S*_*l*_ denote the spline-coefficient tensor in KAN layer *l*. The effective objective used for parameter updates is:

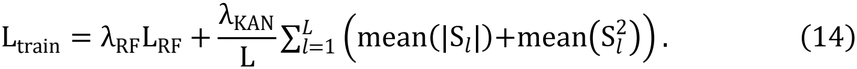

Parameters are optimized with AdamW, step-wise learning-rate decay, and element-wise gradient clipping.

### Prediction

At test time, CARD generates a post-perturbation expression profile for each sampled control cell under the specified perturbation condition. Cell-level predictions are averaged within each condition to obtain a condition-level response profile for downstream analyses. Further details of quantitative evaluation are provided in the Supplementary Methods.

## Data availability

Processed single-cell perturbation datasets were stored as AnnData objects containing harmonized expression matrices, perturbation-condition labels, gene identifiers, and differential-expression annotations. All datasets used for CARD training, evaluation, and application analyses are publicly available. Gene Expression Omnibus accession numbers are GSE90063 for Dixit et al., GSE90546 for Adamson et al., GSE133344 for Norman et al., GSE146194 for the Replogle K562 and RPE1 datasets, GSE136887 for the non-diabetic pancreatic dataset, GSE137766 for the T2D pancreatic dataset, and GSE139944 for sci-Plex.

## Code availability

The source code for CARD is available at https://github.com/ctrl-post/CARD.

## Acknowledgments

This work was supported by funding from the National Natural Science Foundation of China (No.62372210), the Natural Science Foundation of Jilin Province (No.20240101025JJ), and the Scientific Research Innovation Project for Doctoral Students of the Jilin Provincial Department of Education (No. JJKH20250123BS).

## Author Contributions

L.F. contributed to methodology, software, investigation, data curation, and formal analysis, and wrote the original draft. Y.W. contributed to methodology, software, and investigation, and reviewed and edited the manuscript. C.Y. contributed to investigation and formal analysis, and reviewed and edited the manuscript. S.S. and Y.L. performed the baseline experiments. Q.G., S.S., Hao Li, Haonan Lu, and B.L. contributed to the downstream tasks and data analysis. L.F., Y.W., C.Y., Q.G., S.S., Y.L., and M.C. prepared the figures. X.G. and X.F. contributed to study supervision and manuscript review and editing. H.S. supervised the study and contributed to manuscript review and editing. All authors read and approved the final manuscript.

## References

1 Song, B. et al. Decoding heterogeneous single-cell perturbation responses. Nature cell biology 27, 493–504 (2025).

2 Yao, D. et al. Scalable genetic screening for regulatory circuits using compressed Perturb-seq. Nature biotechnology 42, 1282–1295 (2024).

3 Nugent, P. J. et al. Decoding post-transcriptional regulatory networks by RNA-linked CRISPR screening in human cells. Nature methods 22, 1237–1246 (2025).

4 Zheng, X. et al. Massively parallel in vivo Perturb-seq reveals cell-type-specific transcriptional networks in cortical development. Cell 187, 3236–3248. e3221 (2024).

5 Lotfollahi, M. et al. Predicting cellular responses to complex perturbations in high-throughput screens. Molecular systems biology 19, MSB202211517 (2023).

6 Piran, Z., Cohen, N., Hoshen, Y. & Nitzan, M. Disentanglement of single-cell data with biolord. Nature Biotechnology 42, 1678–1683 (2024).

7 Roohani, Y., Huang, K. & Leskovec, J. Predicting transcriptional outcomes of novel multigene perturbations with GEARS. Nature Biotechnology 42, 927–935 (2024).

8 Ota, M. et al. Causal modelling of gene effects from regulators to programs to traits. Nature 650, 399–408 (2026).

9 Gao, Y., Dong, K., Shan, C., Li, D. & Liu, Q. Causal disentanglement for single-cell representations and controllable counterfactual generation. Nature communications 16, 6775 (2025).

10 Viñas Torné, R. et al. Systema: a framework for evaluating genetic perturbation response prediction beyond systematic variation. Nature Biotechnology, 1–10 (2025).

11 Chen, Y. & Zou, J. Simple and effective embedding model for single-cell biology built from ChatGPT. Nature biomedical engineering 9, 483–493 (2025).

12 Zhu, O. & Li, J. Scouter: Predicting Transcriptional Responses to Genetic Perturbations with LLM embeddings. bioRxiv, 2024.2012. 2006.627290 (2024).

13 Islam, S. & Bhattacharya, S. Dynamical systems theory as an organizing principle for single-cell biology. npj Systems Biology and Applications 11, 85 (2025).

14 Richter, T., Wang, W., Palma, A. & Theis, F. J. Generative models of cell dynamics: from Neural ODEs to flow matching. Communications Biology (2026).

15 Fu, Z., Chen, C., Wang, S., Wang, J. & Chen, S. iAODE for benchmarking and continuum modeling of single-cell chromatin accessibility. Communications Biology (2026).

16 Lederer, A. R. et al. Statistical inference with a manifold-constrained RNA velocity model uncovers cell cycle speed modulations. Nature methods 21, 2271–2286 (2024).

17 He, H. et al. scKAN: interpretable single-cell analysis for cell-type-specific gene discovery and drug repurposing via Kolmogorov-Arnold networks. Genome biology 26, 300 (2025).

18 Kamimoto, K. et al. Dissecting cell identity via network inference and in silico gene perturbation. Nature 614, 742–751 (2023).

19 Adamson, B. et al. A multiplexed single-cell CRISPR screening platform enables systematic dissection of the unfolded protein response. Cell 167, 1867–1882. e1821 (2016).

20 Dixit, A. et al. Perturb-Seq: dissecting molecular circuits with scalable single-cell RNA profiling of pooled genetic screens. Cell 167, 1853–1866. e1817 (2016).

21 Replogle, J. M. et al. Mapping information-rich genotype-phenotype landscapes with genome-scale Perturb-seq. Cell 185, 2559–2575. e2528 (2022).

22 Norman, T. M. et al. Exploring genetic interaction manifolds constructed from rich single-cell phenotypes. Science 365, 786–793 (2019).

23 Wolf, F. A., Angerer, P. & Theis, F. J. SCANPY: large-scale single-cell gene expression data analysis. Genome biology 19, 15 (2018).

24 Tirosh, I. et al. Dissecting the multicellular ecosystem of metastatic melanoma by single-cell RNA-seq. Science 352, 189–196 (2016).

25 Cui, H. et al. scGPT: toward building a foundation model for single-cell multiomics using generative AI. Nature methods 21, 1470–1480 (2024).

26 Ruchko, E. et al. β-cell heterogeneity and molecular plasticity in type 2 diabetes: multi-omics perspectives and the role of gut microbiota. Frontiers in Cell and Developmental Biology 13, 1698296 (2025).

27 Liu, W. et al. Dissecting the impact of transcription factor dose on cell reprogramming heterogeneity using scTF-seq. Nature Genetics 57, 2522–2535 (2025).

28 Son, J. et al. BACH2 inhibition reverses β cell failure in type 2 diabetes models. The Journal of clinical investigation 131 (2021).

29 Yu, H., Qian, W., Song, Y. & Welch, J. D. Perturbnet predicts single-cell responses to unseen chemical and genetic perturbations. Molecular Systems Biology 21, 960 (2025).

30 Subramanian, A. et al. A next generation connectivity map: L1000 platform and the first 1,000,000 profiles. Cell 171, 1437–1452. e1417 (2017).

31 Cannon, M. et al. DGIdb 5.0: rebuilding the drug–gene interaction database for precision medicine and drug discovery platforms. Nucleic acids research 52, D1227–D1235 (2024).

32 Zdrazil, B. et al. The ChEMBL Database in 2023: a drug discovery platform spanning multiple bioactivity data types and time periods. Nucleic acids research 52, D1180–D1192 (2024).

33 Knox, C. et al. DrugBank 6.0: the DrugBank knowledgebase for 2024. Nucleic acids research 52, D1265–D1275 (2024).

34 Alsulami, R. et al. Predicting and interpreting cell-type-specific drug responses in the small-data regime using inductive priors. Nature Machine Intelligence, 1–13 (2026).

35 Srivatsan, S. R. et al. Massively multiplex chemical transcriptomics at single-cell resolution. Science 367, 45–51 (2020).

36 Hochhaus, A. et al. From fatal disease to functional cure: 25 years of tyrosine kinase inhibition in chronic myeloid leukemia. Leukemia, 1–19 (2026).

37 Hu, S. et al. LINCS gene expression signature analysis revealed bosutinib as a radiosensitizer of breast cancer cells by targeting eIF4G1. International Journal of Molecular Medicine 47, 72 (2021).

38 Beetham, H. et al. Loss of integrin-linked kinase sensitizes breast cancer to SRC inhibitors. Cancer research 82, 632–647 (2022).

39 Huang, D., Tang, L., Yang, F., Jin, J. & Guan, X. PIK3CA mutations contribute to fulvestrant resistance in ER-positive breast cancer. American journal of translational research 11, 6055 (2019).

40 Menck, K. et al. WNT11/ROR2 signaling is associated with tumor invasion and poor survival in breast cancer. Journal of Experimental & Clinical Cancer Research 40, 395 (2021).

41 Rao, S. et al. Biological function of HYOU1 in tumors and other diseases. OncoTargets and therapy, 1727–1735 (2021).

42 Yoon, S.-H. et al. NSDHL contributes to breast cancer stem-like cell maintenance and tumor-initiating capacity through TGF-β/Smad signaling pathway in MCF-7 tumor spheroid. BMC cancer 24, 1370 (2024).

43 Reaves, D. K. et al. Nuclear localized LSR: a novel regulator of breast cancer behavior and tumorigenesis. Molecular Cancer Research 15, 165–178 (2017).

44 Zeng, L. et al. Identification of nucleobindin-2 as a potential biomarker for breast cancer metastasis using iTRAQ-based quantitative proteomic analysis. Journal of Cancer 8, 3062 (2017).

