## Supplementary Materials for "CARD: causal representation and continuous dynamics for generalizable cellular perturbation response prediction"

#### Supplementary Information

#### Contents

##### Supplementary Notes


Supplementary Note 1: Detailed description of benchmark and application datasets.

Supplementary Note 2: Evaluation metrics and ablation design.

Supplementary Note 3: Systematic bias analysis.

Supplementary Note 4: Pancreatic β-cell state-transition analysis.

Supplementary Note 5: Virtual drug screening and external drug-response evaluation.

Supplementary Note 6: Model implementation and training configuration.


##### Supplementary Figures


Supplementary Fig. 1. Performance comparison of perturbation-response prediction across methods.

Supplementary Fig. 2. Predicted expression of the top 20 differentially expressed genes after single-gene and dual-gene perturbations.

Supplementary Fig. 3. Comparison of CCIRG identification performance among CARD, GEARS, and CPA.

Supplementary Fig. 4. Comparison of total edge counts between the PC-pruned network and the Pearson correlation-based network.

Supplementary Fig. 5. Differences in edge counts for the top 10 genes between the PC network and the Pearson correlation-based network.

Supplementary Fig. 6. Evaluation of CARD-predicted perturbation responses in non-diabetic donor cells.

Supplementary Fig. 7. Reconstruction of disease-related state-transition trajectories for non-driver perturbations.


##### Supplementary Tables


Supplementary Table 1. Overview of datasets from single-cell CRISPR perturbation screens.

### Supplementary Notes

#### Supplementary Note 1: Detailed description of benchmark and application datasets

CARD analyses used seven publicly available single-cell perturbation and application datasets spanning diverse cellular contexts, perturbation modalities, and experimental designs. (i) The Dixit dataset (Dixit et al., Cell 2016) profiles pooled CRISPRi perturbations in K562 cells targeting 19 transcription factors and chromatin regulators, yielding approximately 44,735 high-quality cells after quality control. (ii) The Adamson dataset (Adamson et al., Cell 2016) interrogates the unfolded protein response in K562 cells across 86 sgRNAs, retaining approximately 40,000 cells. (iii) The K562 genome-wide Perturb-seq dataset (Replogle et al., Cell 2022) provides dense coverage of essential genes; perturbation conditions with at least 20 perturbed cells are retained. (iv) The Rhttps://github.com/ctrl-post/CARDPE1 dataset targets cell-cycle and essential regulators in hTERT-immortalized RPE1 cells. (v) The Norman dataset (Norman et al., Science 2019) contains 131 dual-gene perturbations with annotated genetic interactions, including a held-out test partition for evaluating combinatorial generalization. (vi) For the cross-disease application, the ND-T2D dataset (Segerstolpe et al., Cell Metabolism 2016) profiles human pancreatic beta cells from non-diabetic donors and donors with type 2 diabetes (T2D). (vii) For drug-response evaluation, the sci-Plex dataset (Srivatsan et al., Science 2020) provides transcriptomic profiles of MCF7 cells under 188 chemical perturbations. All datasets were processed with Scanpy (Wolf et al., Genome Biology 2018).

#### Supplementary Note 2: Evaluation metrics and ablation design

Metrics are computed for each perturbation condition from the condition-level predicted and observed expression profiles and then averaged across conditions. Single-gene benchmark metrics are summarized across repeated held-out data splits. Dual-gene perturbations are additionally stratified as combo_seen0, combo_seen1, or combo_seen2 according to whether zero, one, or both constituent single-gene perturbations are observed during training.

Ablation experiments quantify the contribution of the major CARD components by removing the GenePT-derived functional embedding, removing causal graph guidance, or replacing the KAN velocity network with a multilayer perceptron. The full model and each variant are evaluated on identical data splits using NMSE and Pearson correlation, with results summarized across independent random seeds. Let $y_{qg}$ denote the observed expression level of gene $g$ under perturbation condition $q$, and let $\hat{y}_{qg}$ denote the corresponding predicted expression level from the model. Let $\bar{x}_{0g}$ denote the mean expression level of gene $g$ under control (unperturbed) conditions. All expression values are on the log-transformed scale unless otherwise noted. The whole-transcriptome mean squared error is calculated as follows:

$$\text{MSE}_q = \frac{1}{N} \sum_{g=1}^{N} \left(\hat{y}_{qg} - y_{qg}\right)^2. \tag{1}$$

Let $D_{q,K}$ denote the set of the $K$ highest-ranked differentially expressed genes supplied by the processed dataset for condition $q$. The corresponding differentially expressed gene (DE-gene) error is:

$$\text{MSE}_{\text{DE},q,K} = \frac{1}{K} \sum_{g \in D_{q,K}} \left(\hat{y}_{qg} - y_{qg}\right)^2. \tag{2}$$

To normalize prediction errors by the magnitude of perturbation-induced transcriptomic changes, we additionally report the following ratio:

$$\text{NMSE}_{\text{DE},q,K} = \frac{\sum_{g \in D_{q,K}} \left(\hat{y}_{qg} - y_{qg}\right)^2}{\sum_{g \in D_{q,K}} \left(\bar{x}_{0g} - y_{qg}\right)^2}, \tag{3}$$

where $\bar{x}_{0g}$ denotes the mean control expression of gene $g$. The denominator is the error of the no-perturbation baseline; a value below one therefore indicates an improvement over predicting the control mean.

For any evaluation gene set $S$, let $\mu_{\hat{y}}$ and $\mu_y$ denote the means of the predicted and observed expression values, respectively, over all genes in $S$. Pearson correlation between condition-level predicted and observed expression is

$$r_{q,S} = \frac{\sum_{g \in S} \left(\hat{y}_{qg} - \mu_{\hat{y}}\right)\left(y_{qg} - \mu_y\right)}{\sqrt{\sum_{g \in S} \left(\hat{y}_{qg} - \mu_{\hat{y}}\right)^2} \sqrt{\sum_{g \in S} \left(y_{qg} - \mu_y\right)^2}}, \tag{4}$$

where $\mu_{\hat{y}}$ and $\mu_{\text{y}}$ are the means of $\hat{y}_{qg}$ and $y_{qg}$, respectively, over genes in $S$, and $\text{corr}(\cdot,\cdot)$ denotes the Pearson correlation coefficient computed over the gene set $S$. Pearson delta instead measures agreement between predicted and observed changes relative to the control mean:

$$r_{\Delta,q,S} = \mathrm{corr}\left(\left\{\hat{y}_{qg} - \bar{x}_{0g}\right\}_{g\in S}, \left\{y_{qg} - \bar{x}_{0g}\right\}_{g\in S}\right). \tag{5}$$

Direction accuracy is the fraction of genes for which the predicted and observed responses have the same sign relative to the control mean:

$$\mathrm{DA}_{q,S} = \frac{1}{|S|}\sum_{g\in S} 1\left[\mathrm{sign}\left(\hat{y}_{qg} - \bar{x}_{0g}\right) = \mathrm{sign}\left(y_{qg} - \bar{x}_{0g}\right)\right], \tag{6}$$

where $1[\cdot]$ denotes the indicator function and $|S|$ is the number of evaluated genes. The code separately reports the fraction of genes whose predicted and observed non-zero changes point in opposite directions:

$$\mathrm{FOD}_{q,S} = \frac{1}{|S|}\sum_{g\in S} 1\left[\mathrm{sign}\left(\hat{y}_{qg} - \bar{x}_{0g}\right)\cdot\mathrm{sign}\left(y_{qg} - \bar{x}_{0g}\right) = -1\right]. \tag{7}$$

Unlike the complement of direction accuracy, the opposite-direction fraction excludes mismatches in which either the predicted or observed change is exactly zero. Metrics are first calculated for each perturbation condition and are then averaged across conditions.

Separate downstream analyses compare predicted and observed perturbation responses at the $\log_2$(fold change) level. For perturbation condition q and gene g, define the observed and predicted expression shifts relative to the mean control expression as :

$$\begin{aligned} \Delta_{qg} &= y_{qg} - \bar{x}_{0g}, \\ \widehat{\Delta}_{qg} &= \hat{y}_{qg} - \bar{x}_{0g}. \end{aligned} \tag{8}$$

where $y_{qg}$, $\hat{y}_{qg}$ and $\bar{x}_{0g}$ are the condition-level observed, predicted, and control means defined above. With a small constant $\varepsilon > 0$ to avoid taking the logarithm of zero, observed and predicted $\log_2$ (fold change) values are

$$\begin{aligned} L_{qg} &= \log_2\left(\frac{y_{qg} + \varepsilon}{\bar{x}_{0g} + \varepsilon}\right), \\ \hat{L}_{qg} &= \log_2\left(\frac{\hat{y}_{qg} + \varepsilon}{\bar{x}_{0g} + \varepsilon}\right). \end{aligned} \tag{9}$$

$\mathrm{Log}_2$(fold change) Pearson correlation is obtained by applying Eq. (4) to the observed and predicted $\log_2$(fold change) vectors over the selected genes. Let $\widehat{D}_{q,K}$ denote the set of the $K$ highest-ranked differentially expressed genes predicted by the model for condition $q$ (in contrast to $D_{q,K}$, which is derived from the observed data). Their observed-set overlap is

$$O_{q,K} = \frac{\left|\hat{D}_{q,K} \cap D_{q,K}\right|}{K}. \tag{10}$$

For pancreatic state-transition analysis, all centroid vectors $(\hat{s}_q, s_{\mathrm{ND}}, s_{\mathrm{T2D}})$ reside in a low-dimensional latent space obtained from a joint embedding of control and perturbed samples. Their dimensionality is determined by the underlying dimensionality reduction method. Let $s_{\mathrm{ND}}$ and $s_{\mathrm{T2D}}$ be the non-diabetic and T2D reference centroids in the joint low-dimensional space, and let $\hat{s}_q$ be the predicted centroid for perturbation $q$. The direction of the predicted transition and its displacement from the non-diabetic reference are summarized by

$$C_q = \frac{\left(\hat{s}_q - s_{\mathrm{ND}}\right)^{\mathrm{T}} (s_{\mathrm{T2D}} - s_{\mathrm{ND}})}{\left\|\hat{s}_q - s_{\mathrm{ND}}\right\|_2 \left\|s_{\mathrm{T2D}} - s_{\mathrm{ND}}\right\|_2}, \tag{11}$$

$$d_q = \left\|\hat{s}_q - s_{\mathrm{ND}}\right\|_2, \tag{12}$$

where $C_q$ is the cosine similarity between the predicted transition and the disease-reference direction, and $d_q$ is the Euclidean distance from the non-diabetic centroid. For drug-response analysis with uncertainty output enabled, let $u_{qg}$ denote the predicted uncertainty score for gene g under condition $q$ ($u_{qg} \in [0,\infty)$), with lower values indicating higher confidence in the prediction), let $\tau$ be the prespecified uncertainty threshold and let $S$ be the evaluated gene set. The low-uncertainty rate is

$$\mathrm{LUR}_q = \frac{1}{|S|} \sum_{g \in S} 1\left[u_{qg} < \tau\right]. \tag{13}$$

These downstream quantities are provided for completeness and are calculated in the corresponding analysis workflows.

#### Supplementary Note 3: Systematic bias analysis

Cell-cycle-associated variation was assessed in the Adamson perturbation dataset. Cells were scored with the Scanpy score_genes_cell_cycle procedure using established S- and G2/M-phase marker sets and were assigned to G0/G1, S, or G2/M phase. For each perturbation condition, phase proportions were calculated, and phase-specific expression profiles were compared after log normalization to quantify variation attributable to cell-cycle composition.

**Evaluation of model performance in eliminating systematic bias**. For each perturbation, cells in each phase were compared with phase-matched control cells using a Wilcoxon rank-sum test ($|\log_2(\text{fold change})| > 0.5$, nominal $P < 0.05$). Genes meeting these criteria in all three phases with concordant $\log_2(\text{fold change})$ direction were defined as cell-cycle-independent response genes (CCIRGs); direction-discordant genes were excluded. This direction-filtered set served as the per-perturbation reference for all model evaluations. Predicted response genes (top-N genes ranked by predicted effect size, and threshold-defined DEGs) were compared with the per-perturbation CCIRG reference, counting direction-matched genes, to quantify recovery of phase-consistent perturbation responses.

#### Supplementary Note 4: Pancreatic beta-cell state-transition analysis

Public human pancreatic beta-cell perturbation profiles from non-diabetic donors were used for CARD training and counterfactual prediction, whereas control cells from donors with T2D were used only as a disease-state reference. The analysis was restricted to the 3,007 genes shared across datasets. Predictions for six held-out transcription-factor perturbations were compared with the corresponding experimental profiles using Pearson correlation of condition-level $\log_2(\text{fold change})$ and the fraction of observed Top-50 or Top-100 differentially expressed genes recovered among the corresponding predicted sets.

Non-diabetic controls, T2D reference cells, and the predicted and observed perturbation states were jointly represented using the first 50 principal components. The normalized vector from the non-diabetic centroid to the T2D centroid defined the disease-reference direction. For each perturbation, cosine similarity to this direction quantified directional agreement, and Euclidean distance from the non-diabetic centroid quantified displacement magnitude. State-transition trajectories were visualized by connecting the corresponding condition centroids in the shared space.

#### Supplementary Note 5: Virtual drug screening and external drug-response evaluation

For virtual drug screening, compounds are mapped to high-confidence target genes using CMAP, DGIdb, ChEMBL, DrugBank, and PharmGKB, and CARD simulates the corresponding target-gene perturbations. Predicted responses are compared with sci-Plex profiles using Pearson correlation over differentially expressed genes and top-20 directional accuracy. The low-uncertainty rate reported for the external drug-analysis workflow is the fraction of evaluated genes whose per-gene uncertainty score falls below its prespecified threshold. In the Bosutinib repurposing analysis, genes responding in both K562 and MCF-7 cells are used as a cross-context reference signature, and shared predicted genes are subjected to Reactome[45], WikiPathways[46], and KEGG[47] enrichment analysis.

#### Supplementary Note 6: Model implementation and training configuration

The KAN-based velocity network was configured with a grid size of 5, a B-spline order of 3, and a two-layer architecture with a hidden dimension of 256. Rectified Flow training uses 100 interpolation timesteps sampled uniformly from [0, 1]. At inference, the predicted post-perturbation state is obtained by integrating the learned velocity field with a 50-step Heun, or second-order Runge–Kutta, ODE solver. The causal subgraph is pruned with the PC algorithm implemented in causal-learn[48] at a significance level of $\alpha = 0.05$, applied to the Pearson correlation backbone. Gene functional embeddings are extracted from the pre-trained GenePT model, producing 1536-dimensional vectors per gene. Training uses the AdamW optimizer with a learning rate of $1 \times 10^{-3}$, weight decay of $1 \times 10^{-4}$, cosine annealing, batch size of 256, and 200 training epochs. For all benchmark experiments, we use five random seeds and report the median ± IQR unless otherwise stated.

### Supplementary Figures

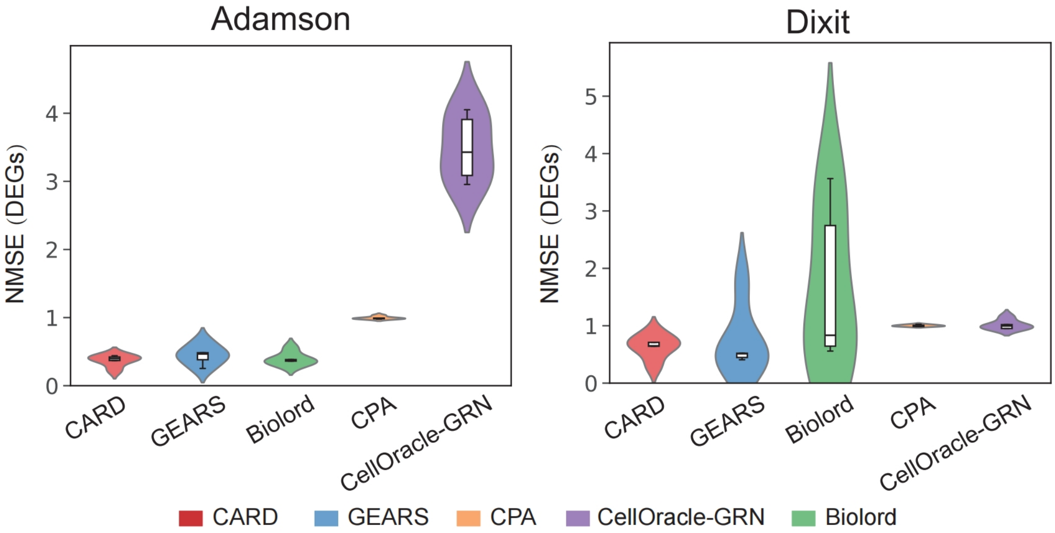


**Supplementary Fig. 1. Performance comparison of perturbation-response prediction across methods.** Violin plots show the distribution of normalized mean squared error (NMSE) on differentially expressed genes (DEGs) for CARD and baseline methods on the Adamson (left) and Dixit (right) datasets.

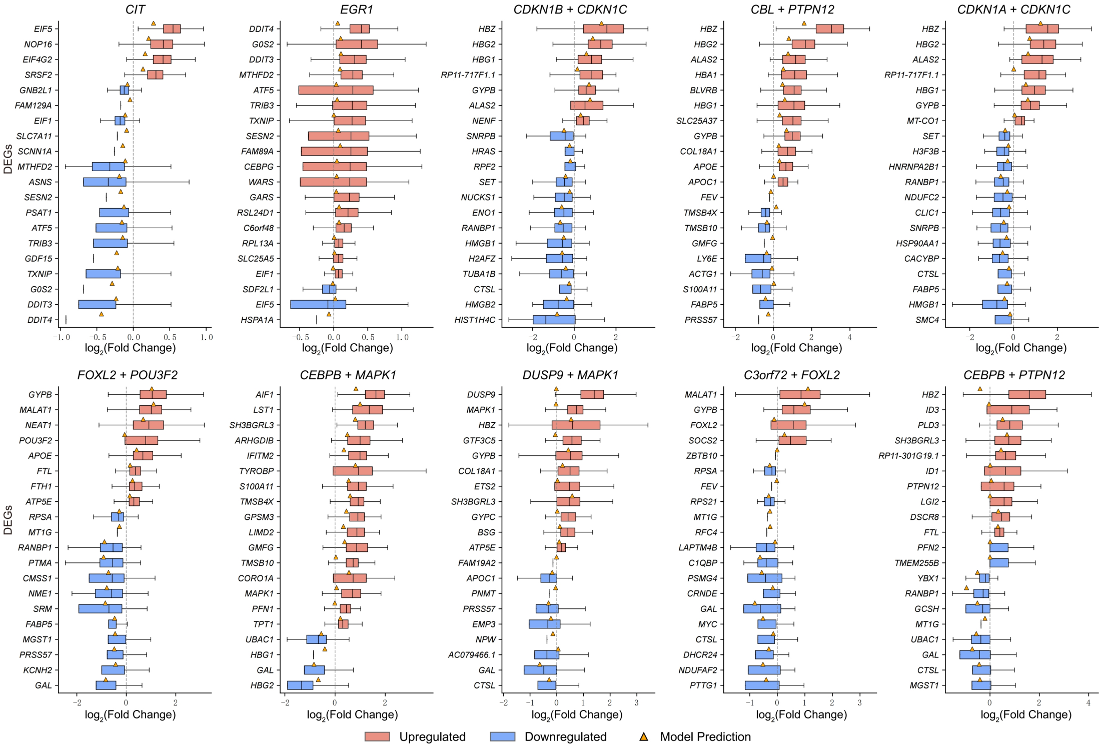



**Supplementary Fig. 2. Predicted expression of the top 20 differentially expressed genes after single-gene and combinatorial perturbations.** Examples from the Dixit and Norman datasets include the single-gene perturbations *CIT* and *EGR1*, and the combinatorial perturbations *CDKN1B*+*CDKN1C*, *CBL*+*PTPN12*, *CDKN1A*+*CDKN1C*, *FOXL2*+*POU3F2*, *CEBPB*+*MAPK1*, *DUSP9*+*MAPK1*, *C3orf72*+*FOXL2* and *CEBPB*+*PTPN12*. Whiskers extend to the most extreme data points within 1.5 times the interquartile range.

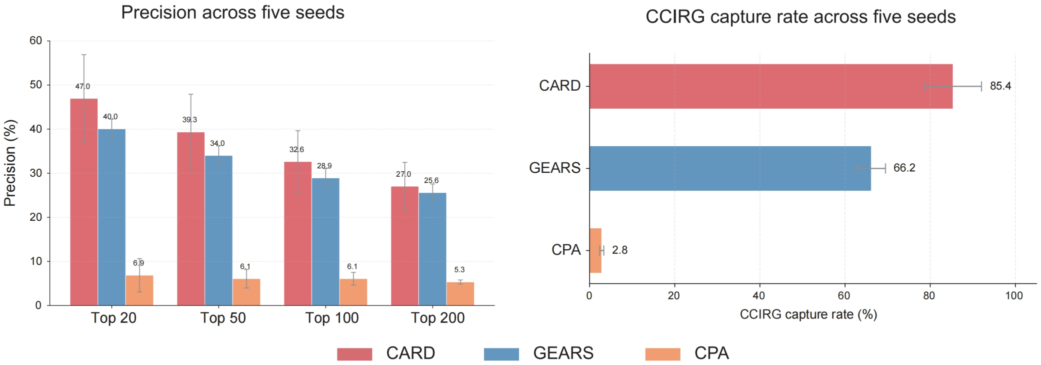


**Supplementary Fig. 3. Comparison of CCIRG identification performance among CARD, GEARS, and CPA.** Left, CCIRG precision at Top-20, Top-50, Top-100, and Top-200 candidate-gene cutoffs. Right, CCIRG capture rate for each method. Bars show the mean across five random seeds, and error bars indicate standard deviation.

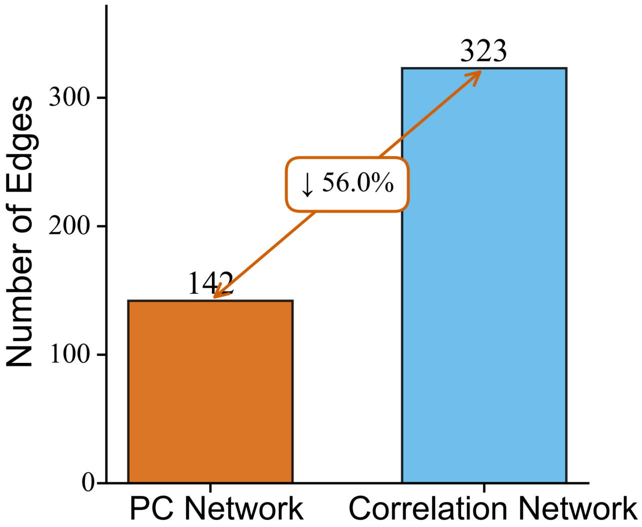


**Supplementary Fig. 4. Comparison of total edge counts between the PC-pruned network and the Pearson correlation-based network.** Using the Dixit dataset as an example, the number of edges was reduced from 323 in the Pearson correlation-based network to 142 after pruning with the PC algorithm.

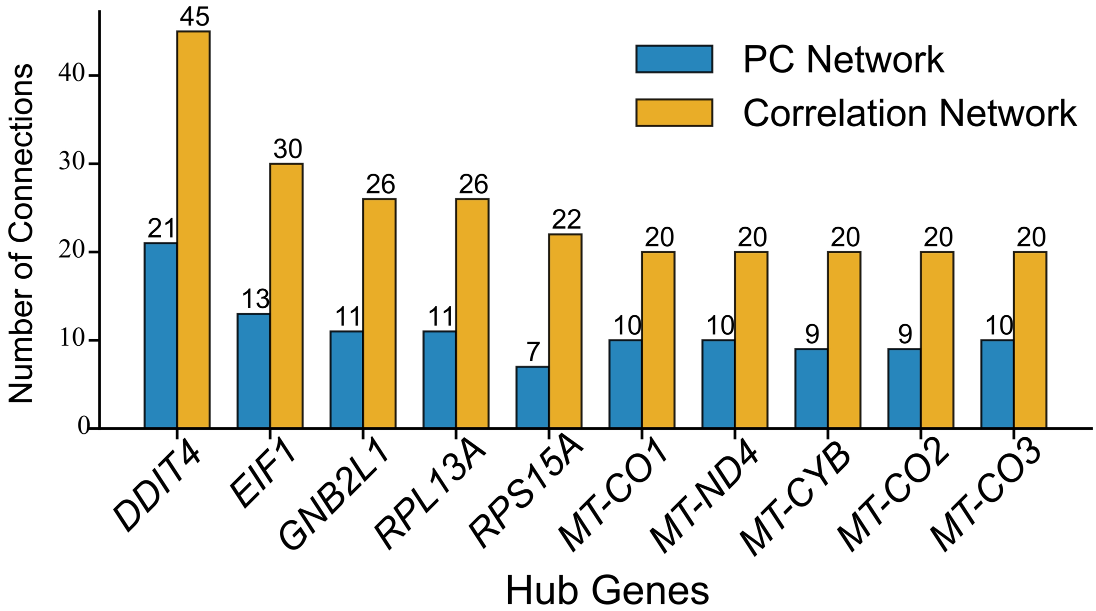


**Supplementary Fig. 5. Differences in edge counts for the top 10 genes between the PC network and the Pearson correlation-based network.** Using the Dixit dataset as an example, the bar chart compares the number of connections in the Pearson correlation-based network and the PC-pruned causal network for the 10 genes with the highest edge counts.

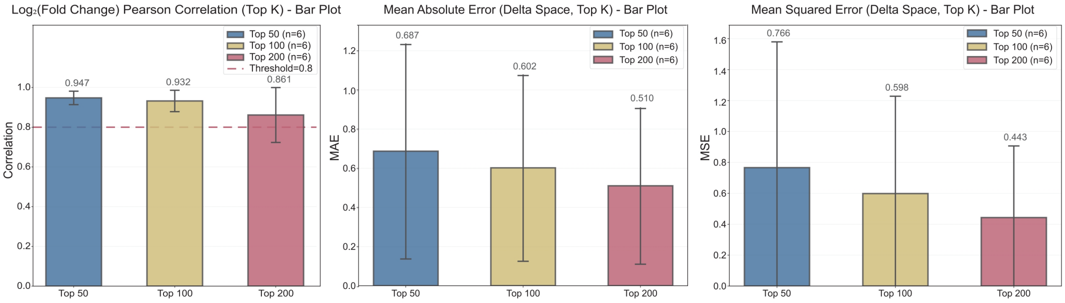


**Supplementary Fig. 6. Evaluation of CARD-predicted perturbation responses in non-diabetic donor cells.** Predicted transcription-factor perturbation responses were compared with the corresponding observed expression profiles. Bar plots summarize Pearson correlation of $\log_2$(fold change) values, MAE, and MSE across different sets of top-ranked genes, including the top 50, top 100, and top 200 genes.

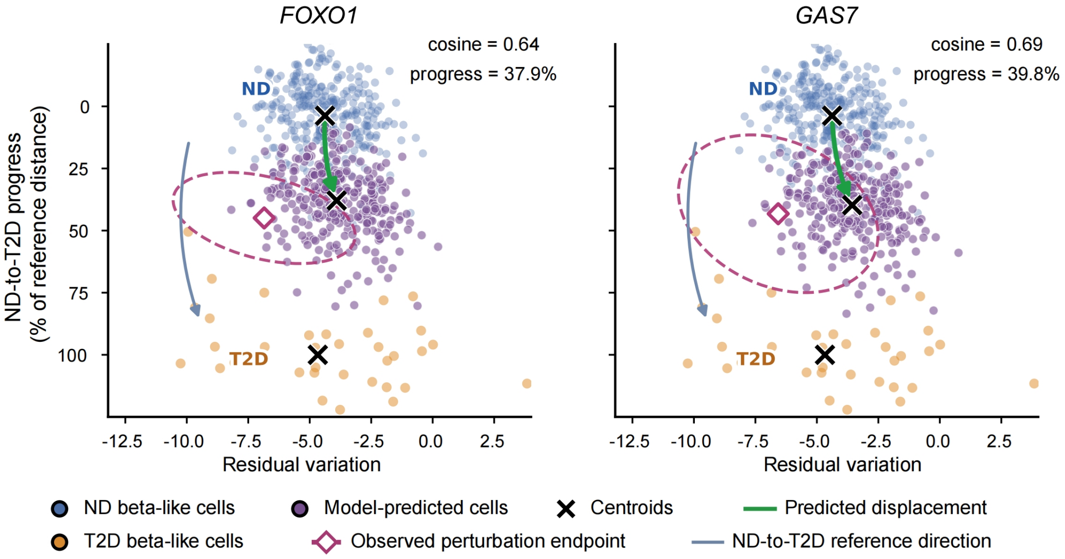


**Supplementary Fig. 7. Reconstruction of disease-related state-transition trajectories for non-driver perturbations.** Principal component projections show unperturbed non-diabetic cells (blue), unperturbed T2D cells (orange), and CARD-predicted post-perturbation states (purple) for the non-driver factors *FOXO1* and *GAS7*. The embedded progression scores and cosine alignment values quantify the magnitude and direction of each transition from the non-diabetic centroid toward the disease reference.

### Supplementary Tables

**Supplementary Table 1. Overview of datasets from single-cell CRISPR perturbation screens.** All datasets were obtained from pooled CRISPR-based perturbation screens profiled by single-cell RNA-sequencing. “Control cells” correspond to non-targeting or untreated cells; “perturbed cells” represent cells harbouring at least one genetic perturbation. The term “two-gene combinations” describes intra-cell dual perturbations, which are only available in the Norman dataset.

### References


45 Gillespie, M. *et al.* The reactome pathway knowledgebase 2022. *Nucleic acids research* **50**, D687-D692 (2022).

46 Agrawal, A. *et al.* WikiPathways 2024: next generation pathway database. *Nucleic acids research* **52**, D679-D689 (2024).

47 Kanehisa, M. & Goto, S. KEGG: kyoto encyclopedia of genes and genomes. *Nucleic acids research* **28**, 27-30 (2000).

48 Zheng, Y. *et al.* Causal-learn: Causal discovery in python. *Journal of Machine Learning Research* **25**, 1-8 (2024).
